# Ligands and pathway-selective mutation reshape CCR5 activation landscapes

**DOI:** 10.64898/2026.12.01.770525

**Authors:** Raphaël Feser, Camila Branco, Simone Aureli, Oliver Hartley, Francesco Luigi Gervasio

## Abstract

G protein-coupled receptors (GPCRs) are conformationally flexible cell-surface receptors that undergo conformational changes between inactive and active states to regulate cell signaling. Experimental structures of the chemokine receptor CCR5, a GPCR, in complex with chemokines have defined these two states but do not reveal how the ligands reshape the thermodynamic landscape connecting them. Here, we use enhanced-sampling molecular dynamics simulations to reconstruct the intrinsic activation free-energy landscapes of CCR5 in the unbound (apo) state and in complex with two engineered CCL5 variants that differ only in their N-terminal region, the antagonist [5P7]CCL5 and the superagonist [6P4]CCL5. Apo- and [5P7]CCL5-bound CCR5 predominantly populate inactive-like conformations, whereas [6P4]CCL5 stabilizes an active-like ensemble corresponding to the G-protein coupled state. Protein structure network and structural analyses show that the two ligands impose distinct constraints on the active-like ensemble, identifying the W248^6×48^–Y251^6×51^ region within the transmembrane helices 3, 6, and 7 (TM3/TM6/TM7) core as a ligand-sensitive element of allosteric communication. Perturbation of this region by the Y251A substitution flattens the [6P4]CCL5-bound activation landscape and alters conformational preferences extending from the transmembrane chemokine-binding pocket to the intracellular coupling surface. In cells, Y251A reduces the apparent binding affinity of both chemokines but retains a robust calcium response to [6P4]CCL5. In contrast, [6P4]CCL5-induced arrestin-2 recruitment is strongly impaired. Together, these findings implicate the W248^6×48^–Y251^6×51^ region as a mechanistic control point linking chemokine recognition, CCR5 activation thermodynamics, and signaling selectivity. Importantly, our workflow enables the structural interrogation of experimentally elusive conformational ensembles, such as active-like conformations of antagonist-bound CCR5, and exploits their mechanistic information to guide subsequent simulations and functional experiments.

## 1 Introduction

Chemokines are small signaling proteins that regulate immune-cell migration and coordinate inflammatory responses [1]. They act through chemokine receptors, a subfamily of class A G protein-coupled receptors (GPCRs), whose activation involves coordinated rearrangements of the transmembrane bundle, leading to opening of the intracellular coupling cavity, which allows the receptor to engage its intracellular signaling partners (G proteins and arrestins) and drive signal transduction [1, 2].

CCR5 is a chemokine receptor expressed on immune cells and activated by the chemokines CCL3, CCL4, and CCL5. CCR5 is a prominent pharmacological target, serving as a major co-receptor for HIV-1 entry and implicated in inflammatory disease and cancer progression [1, 3, 4]. Structural characterization of CCR5 has been central to understanding its activation mechanism and to guiding drug discovery. However, chemokine-bound CCR5 structures have been difficult to obtain, in part because native chemokines tend to aggregate at the concentrations required for structural studies [5] and often lack the affinity to form stable complexes at the lower concentrations that limit aggregation [5].

Chemokines engage CCR5 at two main sites. The extracellular N-terminus of the receptor binds the folded core of the chemokine (chemokine recognition site 1, CRS1), whereas the flexible N-terminus of the chemokine inserts into a pocket within the transmembrane bundle (chemokine recognition site 2, CRS2), the equivalent of the orthosteric site of other class A GPCRs [6, 7].

N-terminally engineered high-affinity CCL5 analogs have been particularly useful for overcoming these limitations, and potent analogs spanning a spectrum of signaling activities have been described [8]. Two in particular have provided key structural endpoints for CCR5 activation: the antagonist [5P7]CCL5 stabilized an inactive-state CCR5 structure [6], whereas the superagonist [6P4]CCL5 enabled determination of an active CCR5–Gi complex [7]. These structures show that closely related chemokine analogs can stabilize distinct receptor conformations, but not the energetics linking them: how far each ligand shifts the equilibrium between inactive and active states, or how that effect is transmitted from CRS2 to the intracellular face.

Molecular dynamics (MD) simulations can complement static structures by describing receptor dynamics at atomic detail [9, 10, 11]. Previous simulations have provided insights into CCR5 plasticity [12, 13, 14, 15], ligand recognition [12, 16, 15], cholesterol effects [17], dimerization [18], and mutation-dependent rearrangements [19]. However, reconstructing a quantitative activation free-energy landscape remains challenging because GPCR activation occurs on long timescales and involves both collective helix rearrangements (the macroswitch), notably the outward displacement of transmembrane helix 6 (TM6), and local rearrangements of conserved motifs (the microswitches) [20]. Collective variable (CV) based enhanced sampling can address this timescale problem, but its reliability depends on descriptors that capture both large-scale activation motions and local structural changes [21, 22, 23, 24, 25, 26].

To address this problem, we used OneOPES, an enhanced-sampling strategy well suited for reconstructing reproducible activation free-energy landscapes of class A GPCRs [27, 28]. The approach combines a path CV describing progression between inactive- and active-like receptor conformations with auxiliary CVs that promote sampling of local microswitch rearrangements. It has previously been applied to the *β*_1_-adrenergic and *µ*-opioid receptors under different ligand and environmental conditions, yielding converged and reproducible activation landscapes [28, 29].

Here, we apply this framework to CCR5 in the apo state and in complex with the antagonist [5P7]CCL5 or the superagonist [6P4]CCL5, without bound intracellular transducers, to investigate the intrinsic, ligand-driven free-energy landscape of CCR5 activation. We complement these free-energy calculations with unbiased simulations and protein structure network analysis [30], identifying a ligand-sensitive region linking CRS2 to the intracellular face. Finally, we test the consequences of perturbing this region at Y251^6×51^ by combining additional free-energy calculations with measurements of chemokine binding, calcium signaling, and arrestin-2 recruitment in cells.

## 2 Results

Our simulations combine enhanced sampling and unbiased MD to examine whether the distinct pharmacological profiles of [5P7]CCL5 and [6P4]CCL5 are reflected in the intrinsic activation free-energy landscape of CCR5 in the absence of bound intracellular transducers. We first characterized the unbound receptor (apo-CCR5) to establish a thermodynamic baseline, and then compared it with CCR5 bound to the antagonist [5P7]CCL5 and the superagonist [6P4]CCL5.

CCR5 activation involves large-scale rearrangements across several transmembrane helices, which constitute the macroswitch component of GPCR activation [10, 28]. To describe these conformational changes, we constructed a CCR5-specific collective variable, the Activation Path (AP), based on the path-CV formalism [31]. An inactive-to-active transition between the 5UIW [6] and 7O7F [7] structures was generated by steered MD, and eight ordered reference conformations were selected along this trajectory following Hovan et al. [32] (Fig. 1A,B). Their superposition shows the outward displacement of the intracellular end of TM6, together with accompanying changes, notably in TM7 and helix 8 (H8). AP was defined on receptor C*α* atoms only (TM5–TM7 and H8, after alignment on TM1–TM3) and was applied identically to all systems below.

**Figure 1:**
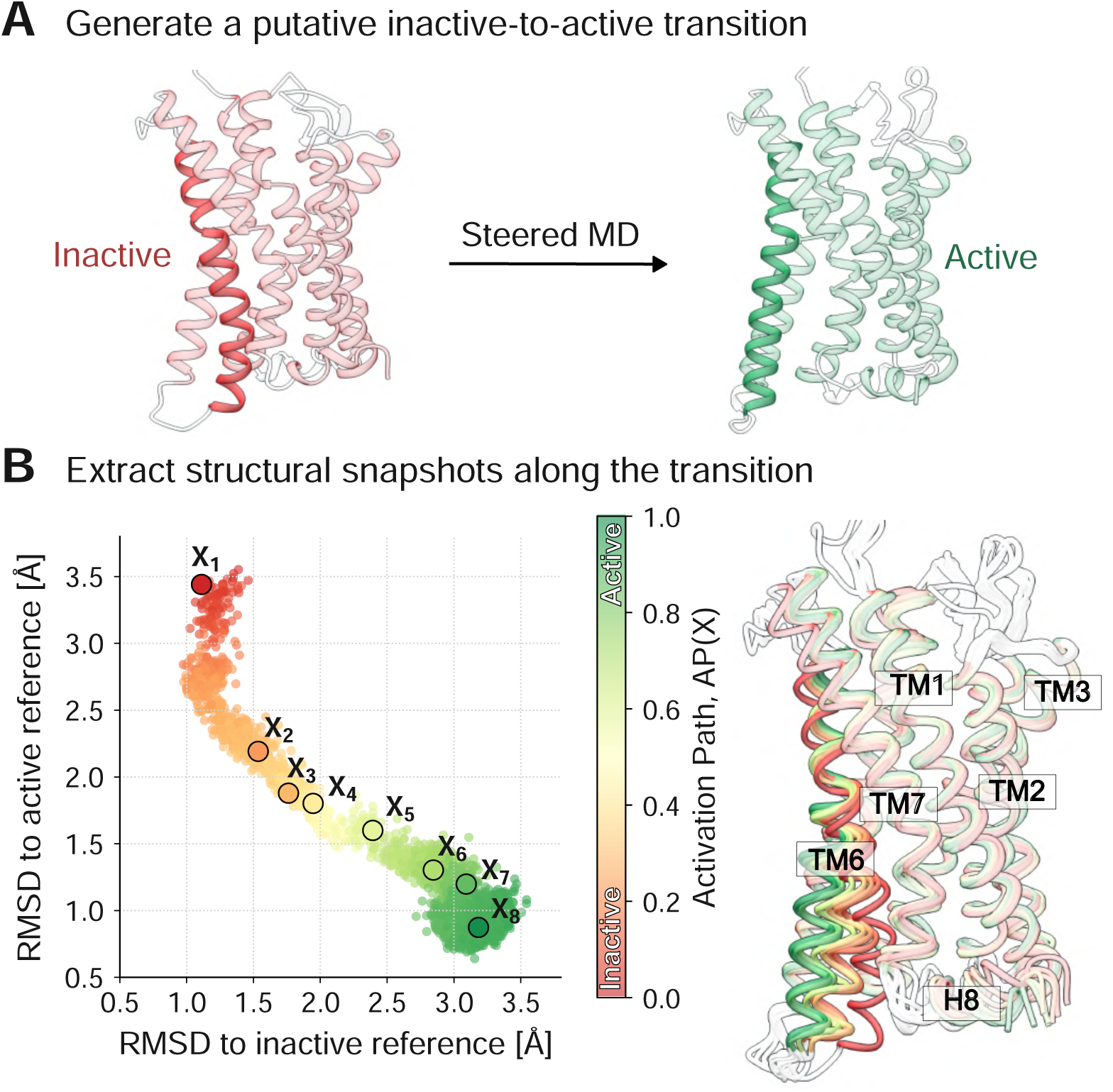
Construction of the Activation Path CV. (A) Steered MD simulations generating trajectories that connect PDB 5UIW (inactive CCR5, red) [6] and PDB 7O7F (active CCR5, green) [7]. Intermediate conformations were extracted from these trajectories following Hovan et al. [32]. (B) Outcome of a steered MD simulation projected onto the (RMSD_inactive_, RMSD_active_) space. Points are colored by AP value (color bar), from inactive-like (red) to active-like (green). Circles X_1_–X_8_ mark the eight reference structures selected as waypoints. On the right, these structures are superimposed using the same color gradient. This superposition highlights the outward displacement of the intracellular end of TM6, together with changes in TM7 and the reorientation of helix 8 (H8).

The eight reference structures act as waypoints along AP. At each step of the simulation, the current configuration (X) is compared with each of the N = 8 reference structures (X_i_), and its position along the inactive-to-active pathway is determined from the corresponding root-mean-square deviations (RMSDs), R[X *—* X_i_]. The resulting AP value is given by:

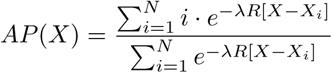

The parameter *λ* controls the smoothness of the path coordinate, determining how strongly the AP value is weighted towards the closest reference structures.

Following the approach of Provasi et al. [33], we normalized AP between 0 (inactive end) and 1 (active end) and defined the inactive-like and active-like conformational pools as AP *<* 0.4 and AP *>* 0.6, respectively. Further details of the construction of AP and its sampling are provided in Methods and SI Appendix.

### 2.1 Ligand binding reshapes the CCR5 activation landscape

[5P7]CCL5 and [6P4]CCL5 occupy CRS2 in broadly similar poses (Fig. 2A); however, differences in their N-terminal sequences give rise to distinct conformational features within the receptor (Fig. 2B,C). To examine how these subtle differences affect the thermodynamics of receptor activation, we compared the free-energy profiles of the apo and chemokine-bound systems along AP.

**Figure 2:**
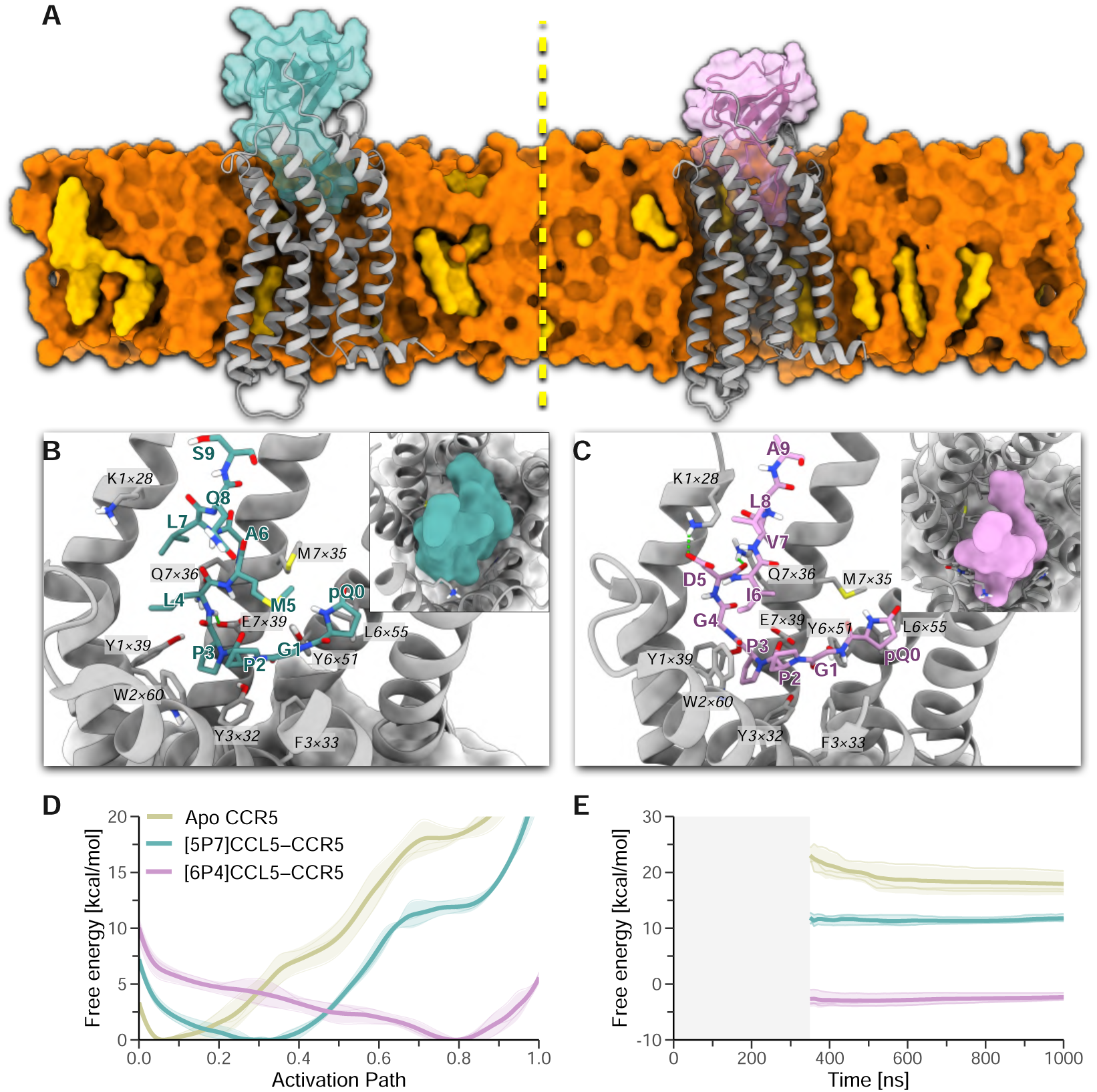
Ligand-dependent effects on CCR5 activation free energy. (A) Simulation systems of CCR5 in complex with [5P7]CCL5 or [6P4]CCL5 embedded in a mixed POPC/cholesterol membrane. CCR5 is shown in gray, [5P7]CCL5 in teal, [6P4]CCL5 in purple, POPC in orange, and cholesterol in yellow. (B,C) CRS2 of (B) [5P7]CCL5–CCR5 and (C) [6P4]CCL5–CCR5. Amino acids belonging to the N-terminal regions of the chemokines are displayed as sticks and labeled accordingly. pQ denotes the N-terminal pyroglutamate (residue 0), which forms spontaneously in solution. Insets on the right show the chemokine analogs through their solvent-exposed surface. [5P7]CCL5 is colored in teal, whereas [6P4]CCL5 is colored in purple. (D) One-dimensional free-energy profiles reweighted along the Activation Path CV for apo-CCR5, [5P7]CCL5–CCR5, and [6P4]CCL5–CCR5, shown as solid lines in olive, teal, and purple, respectively. (E) Evolution of ΔG_activation_, the free-energy difference between the active-like and inactive-like pools, over simulation time (positive values indicate a preference for the inactive-like pool). For both (D) and (E), the average across three independent simulations is shown as a bold line, while the transparent area represents the standard deviation among them.

As displayed in the one-dimensional free-energy profiles (Fig. 2D), apo-CCR5 showed its deepest minimum in the inactive region of AP, whereas active-like conformations remained high in free energy. We define ΔG_activation_ as the free-energy difference between the active-like and inactive-like pools, so that positive values indicate a preference for the inactive-like pool. For apo-CCR5, ΔG_activation_ = 16.7 *±* 1.6 kcal/mol (mean *±* SD of three independent simulations). Similarly, the [5P7]CCL5-CCR5 heterocomplex revealed a minimum in the inactive region of AP, as expected, despite this basin being closer to the intermediate region with respect to apo-CCR5. Surprisingly its ΔG_activation_ was lower than that of apo-CCR5 (12.0 *±* 0.8 kcal/mol), although active-like conformations remained strongly disfavored.

In contrast, [6P4]CCL5 markedly shifted the CCR5’s free-energy landscape, inducing the formation of a clear minimum in the active-like region of AP, with ΔG_activation_ = *−*3.5 *±* 1.1 kcal/mol. The antagonist and superagonist therefore differ in which conformational pool is thermodynamically favored, with [5P7]CCL5 retaining the preference for inactive-like CCR5 observed in the apo receptor. Convergence of the free-energy estimates is supported by Fig. 2E, which shows that the ΔG_activation_ remains stable over the final ∼400 ns of the 1-*µ*s OneOPES simulations.

To examine how these ligand-induced changes in the free-energy landscapes along AP relate to the structural features associated with CCR5 activation, we further analyzed the organization of conserved GPCR microswitches along AP. Projections involving the DRY, NPxxY, and PIY motifs revealed ligand-dependent differences in their conformational organization and are presented in SI Appendix (Fig. S5).

### 2.2 Ligand binding reorganizes CCR5 allosteric communication pathways

We next examined how ligand binding reorganizes the network of interactions connecting CRS2 to the intracellular face. To this end, we built protein structure networks (PSNs) from 1 *µ*s unbiased MD trajectories initiated from representative inactive- and active-like conformational pools of both chemokine-bound systems, enabling a state-matched comparison of their network organization (see “Methods” for further details). For each ensemble, we extracted the “metapath”, i.e., the subnetwork comprising the most recurrent nodes and links among the shortest paths connecting dynamically correlated residues [30, 34]. Recurrence describes the fraction of these paths in which a given node or link appears, highlighting network elements shared by many predicted communication paths.

Marked differences emerged between the active-like metapaths of the two chemokine-bound systems, even though the underlying networks are broadly similar (SI Appendix). Indeed, only 21% of nodes and 2% of edges were shared between the metapaths of [5P7]CCL5-CCR5 and [6P4]CCL5-CCR5, whereas their inactive-like metapaths shared 62% of nodes and 28% of edges. This contrast is readily apparent in the direct metapath comparisons (SI Appendix, Fig. S13 for the active-like pool and Fig. S14 for the inactive-like pool). Ligand-dependent network rearrangements are therefore more strongly accentuated in the active-like conformational pool, which is thus the focus of the analysis below. Additional information on apo-CCR5 and inactive-like conformational pools is provided in SI Appendix (Figs. S7–S12).

Within the active-like pool, the metapath of [6P4]CCL5-CCR5 comprised 51 nodes and 50 edges, compared with 43 nodes and 41 edges in [5P7]CCL5-CCR5, suggesting a broader set of recurrent communication routes. The two metapaths also differed in the distribution of their high-recurrence links (Fig. 3A,B). In [6P4]CCL5–CCR5, these links span TM5–TM7 and converge on the TM3/TM6/TM7 core, where W248^6×48^ (the toggle switch; superscripts denote GPCRdb generic residue numbering [35]) connects to Y244^6×44^ and I116^3×40^ of the PIY motif, the CCR5 variant of the conserved class A GPCR PIF motif. The high-recurrence links in this region (Fig. 3C) suggest a central role for the toggle-switch region in the inferred communication network. In [5P7]CCL5–CCR5, by contrast, prominent links are concentrated along a route involving D76^2×50^ on TM2, while W248^6×48^ contributes only with one low-recurrence link. This redistribution toward TM1–TM3 suggests a reduced contribution of the toggle-switch region to allosteric communication in the antagonist-bound ensemble.

**Figure 3:**
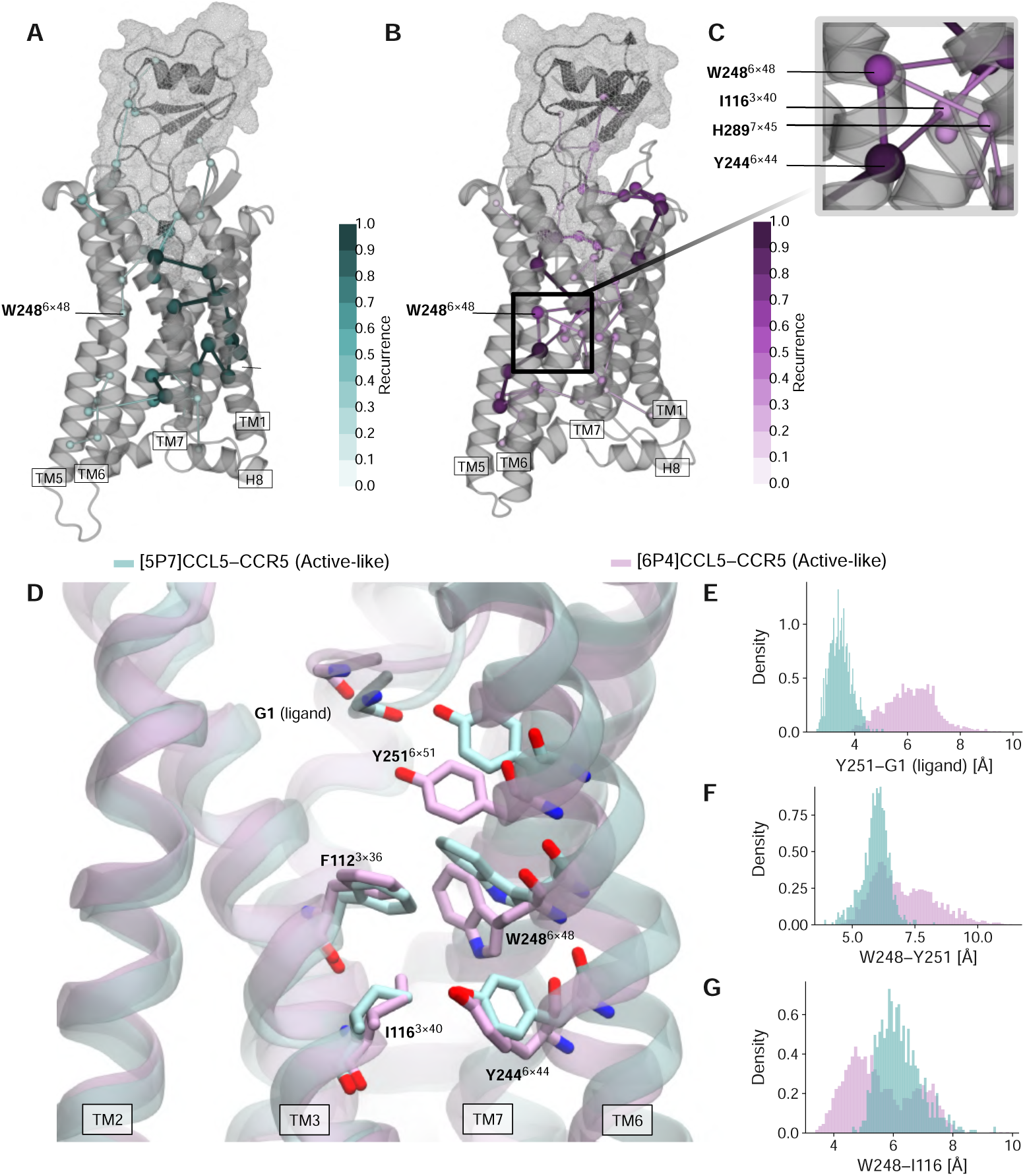
Ligand-dependent allosteric communication in active-like CCR5 pools. (A,B) Active-like metapaths for (A) [5P7]CCL5–CCR5 and (B) [6P4]CCL5–CCR5. Nodes and edges are colored by recurrence, i.e., the fraction of correlation-filtered shortest paths in which they appear. Node size and edge thickness are scaled proportionally to recurrence. (C) Magnified view of the TM3/TM6/TM7 core in the [6P4]CCL5–CCR5 metapath, highlighting the toggle switch W248^6×48^ (TM6) and the neighboring residues I116^3×40^ (TM3), H289^7×45^ (TM7), and Y244^6×44^ (TM6). (D) Representative active-like conformations from the unbiased trajectories used for PSN construction, showing the chemokine (gray mesh) and the residues Y251^6×51^, F112^3×36^, W248^6×48^, I116^3×40^, and Y244^6×44^ of the TM3/TM6/TM7 core. (E–G) Distance distributions for (E) Y251^6×51^–G1 of the chemokine, (F) W248^6×48^–Y251^6×51^, and (G) W248^6×48^–I116^3×40^. [5P7]CCL5–CCR5 is colored in teal and [6P4]CCL5–CCR5 in purple.

To relate these network differences to the local conformation of the TM3/TM6/TM7 core, we analyzed distances involving the bound chemokines, Y251^6×51^, W248^6×48^, and I116^3×40^ in the unbiased trajectories used for PSN construction (Fig. 3D–G). The distance between Y251^6×51^ and the chemokines’ G1 is narrowly distributed in [5P7]CCL5–CCR5 (mean distance of 3.5 *±* 0.4 Å), indicating a close and persistent contact between Y251^6×51^ and [5P7]CCL5 (see Fig. 3E). Conversely, the distribution shifts toward larger values in [6P4]CCL5–CCR5, with a mean distance of 6.1*±*1.0 Å and greater variability, consistent with a less constrained arrangement of Y251^6×51^ relative to the chemokine N-terminus.

These distinct behaviors of Y251^6×51^ are accompanied by changes in its interaction with W248^6×48^ deeper in the receptor. In [5P7]CCL5–CCR5, the distribution of the distance between Y251^6×51^ and W248^6×48^ is narrow (see Fig. 3F), centered at 5.9*±*0.5 Å, consistent with a closer and more restricted arrangement of these two residues. In [6P4]CCL5–CCR5, the same distance spans a broader range (i.e., 7.1 *±* 1.2 Å), indicating greater variability in the local arrangement of Y251^6×51^ and W248^6×48^ along TM6.

The W248^6×48^-I116^3×40^ distance also shows a ligand-dependent trend. [5P7]CCL5–CCR5 displays a unimodal and relatively narrow distribution with a mean value of 6.2*±*0.7 Å, consistent with a restricted arrangement of the toggle switch relative to the PIY motif (see Fig. 3G). In contrast, [6P4]CCL5–CCR5 exhibits a bimodal distribution with peaks at *∼*4.8 Å and *∼*7.1 Å (mean value of 5.6 *±* 1.1 Å), reflecting access to distinct arrangements of the toggle switch relative to the PIY motif.

### 2.3 Y251A reshapes the activation landscape of [6P4]CCL5-bound CCR5

The PSN analysis and distance distributions point to the W248^6×48^-Y251^6×51^ region as a prominent component of the [6P4]CCL5-bound communication network, suggesting that perturbation of Y251^6×51^ may alter the coupling between ligand engagement and receptor activation. To test this, we performed OneOPES simulations of [6P4]CCL5-bound Y251A CCR5 using the same protocol as for the wild-type (WT) systems (Fig. 4A). The outcomes are reported in Fig. 4B: the mutation markedly changes the activation landscape relative to WT CCR5, resulting in a flatter free-energy profile along the AP CV. Low-free-energy states are distributed over a broader range of AP values, and the free-energy penalty associated with the inactive-like region is reduced. Consistent with this broader landscape, the estimated free-energy difference between the active-like and inactive-like pools remains close to zero until the end of the simulations, whereas WT CCR5 preserved a clear preference for the active state (Fig. 4C).

**Figure 4:**
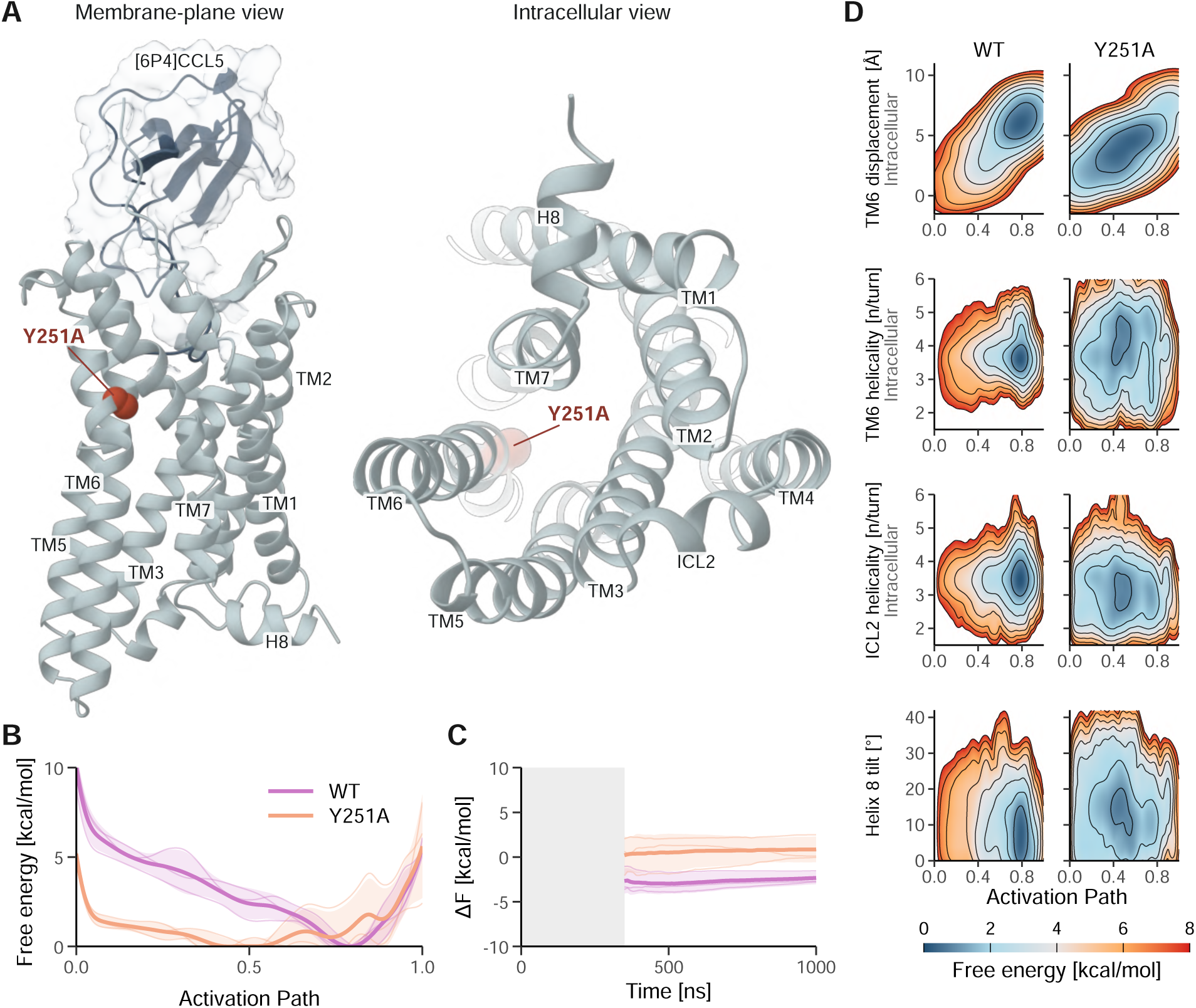
Y251A reshapes the activation landscape and intracellular conformational preferences of [6P4]CCL5-bound CCR5. (A) Structural views of [6P4]CCL5-bound Y251A CCR5, shown in a membrane-plane view (left) and an intracellular view (right). The mutation site is highlighted as a red sphere, and the intracellular view locates the helices and ICL2. (B) Free-energy profiles along the Activation Path (AP) for WT CCR5 (purple) and Y251A (orange). (C) Evolution of ΔG_activation_ over simulation time, using the same colors as in panel B. Negative values indicate a preference for the active-like pool. (D) Reweighted two-dimensional free-energy surfaces for WT CCR5 (left column) and Y251A (right column), reconstructed along AP and, from top to bottom, intracellular TM6 displacement, intracellular TM6 helical periodicity, ICL2 helical periodicity, and H8 tilt. Helical periodicity is expressed as residues per turn. Colors indicate free energy according to the scale below.

We next examined whether this flatter activation landscape was accompanied by changes at the intracellular surface through which CCR5 engages its transducers. To this end, we reweighted two-dimensional free-energy surfaces along AP and four structural descriptors of the intracellular transducer-binding region: intracellular TM6 displacement, TM6 helical periodicity, intracellular loop 2 (ICL2) helical periodicity, and H8 tilt (Fig. 4D).

TM6 outward displacement increases along AP in both systems. In WT CCR5, the deepest basin corresponds to a large intracellular TM6 displacement in the active-like region. In Y251A CCR5, by contrast, the global minimum is located at intermediate AP values (*∼*0.4–0.6) and smaller TM6 displacements, indicating a reduced preference for the fully open state. Likewise, the mutation also affects the local geometry of TM6 and ICL2. In WT CCR5, the end of TM6 displays a periodicity close to an ideal *α*-helix (*∼*3.6 residues per turn), whereas Y251A seems to prefer wider helices, approaching the *π*-helix value (*∼*4.4 residues per turn). ICL2 similarly exhibits a broader low-free-energy region in Y251A, with the minimum shifted towards lower periodicities, indicating a helical geometry more closely resembling a 3_10_-helix (3.0 residues per turn). Lastly, the H8 minimum shifts toward larger tilt angles in Y251A (Fig. 4D, bottom row), indicating a preferred orientation further from the membrane plane.

### 2.4 Y251A selectively impairs arrestin recruitment

The changes at the intracellular face prompted us to examine the functional consequences of perturbing the W248^6×48^–Y251^6×51^ region using Y251A. We compared WT and Y251A receptors using saturation binding, calcium flux, and arrestin-2 (Arr2) bioluminescence resonance energy transfer (BRET) assays across a range of concentrations of [5P7]CCL5 and [6P4]CCL5 (Fig. 5).

**Figure 5:**
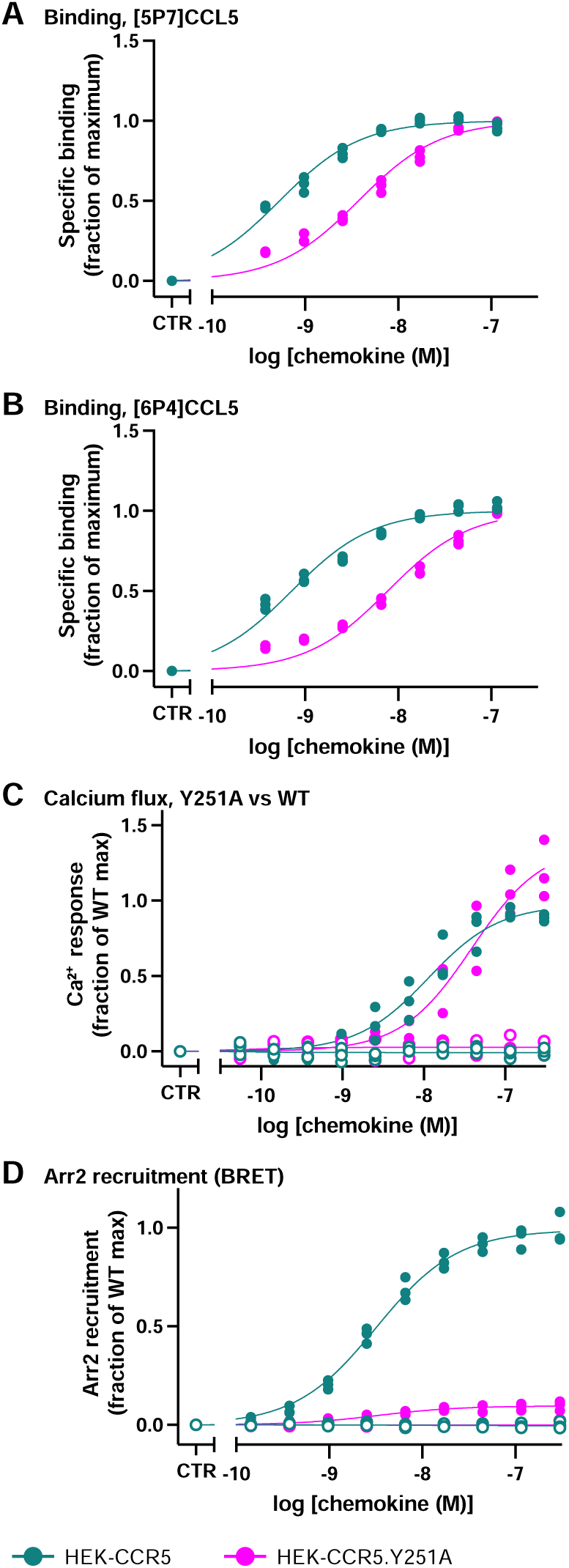
Effect of Y251A on chemokine binding and signaling in HEK293T cells. (A,B) Saturation binding of TAMRA-labeled [5P7]CCL5 (A) and [6P4]CCL5 (B) to cells expressing WT CCR5 (teal) or Y251A CCR5 (magenta). Specific binding (parental cells subtracted) is normalized to the fitted maximum of each experiment and cell line. (C) Calcium responses to [5P7]CCL5 (open symbols) and [6P4]CCL5 (filled symbols), normalized to the maximal response to [6P4]CCL5 on WT CCR5 in the same experiment. (D) Arr2 recruitment measured by BRET (area under the ΔBRET curve), normalized as in (C). Symbols show data from independent experiments (n = 3). CTR, no chemokine. Individual experiments, maximal responses and their correction for surface expression are in SI Appendix, Figs. S15–S17 and Table S2.

The Y251A substitution reduced the apparent binding affinity of both chemokines (Fig. 5A,B), with half maximal binding concentration increasing from 0.53 nM (95% CI 0.45–0.62) to 3.7 nM (3.0–4.7) for [5P7]CCL5 and from 0.72 nM (0.58–0.88) to 7.7 nM (5.5–10.7) for [6P4]CCL5, approximately 7- and 11-fold, respectively. Despite this loss of affinity, [6P4]CCL5 elicited a robust calcium response on Y251A CCR5 (Fig. 5C). The EC_50_ of [6P4]CCL5 was 11 nM (95% CI 8.4–15) on WT and 39 nM (27–56) on Y251A, a 3.4-fold difference, with a maximal response approximately 1.4-fold higher than on WT, likely a reflection of Y251A cells carrying a higher (1.9-fold) level of surface receptor than WT cells (SI Appendix, Table S2A). [5P7]CCL5 showed no detectable calcium response in either receptor.

A markedly different behavior emerged in the arrestin-2 recruitment assay (Fig. 5D). While [6P4]CCL5 produced a robust concentration-dependent response on WT, the maximal response on Y251A was reduced by approximately 90%. Taking account of the lower surface receptor level of the mutant in the reporter cells, the reduction remained pronounced (approximately 80%) (SI Appendix, Table S2B). [5P7]CCL5 did not elicit detectable recruitment in either receptor. Under [6P4]CCL5 stimulation, Y251A therefore preserves calcium signaling while strongly reducing arrestin-2 recruitment, a pathway-selective phenotype consistent with the redistribution of the receptor conformational ensemble.

## 3 Discussion

In this study, we used enhanced-sampling simulations to describe how chemokine binding changes the thermodynamic landscape of CCR5 activation. By combining OneOPES free-energy calculations with PSN analysis, we relate the pharmacological profiles of [5P7]CCL5 and [6P4]CCL5 to how readily CCR5 adopts active-like conformations and to how its internal communication network is organized. These analyses identified the W248^6×48^–Y251^6×51^ region as a ligand-sensitive element of the activation core, prompting us to test the consequences of perturbing it at Y251^6×51^.

The reconstructed free-energy landscapes show that apo-CCR5 predominantly favors inactive-like conformations, whereas the superagonist [6P4]CCL5 stabilizes active-like conformations (Fig. 2). While the antagonist [5P7]CCL5 does lower the energetic penalty for accessing active-like conformations relative to apo-CCR5, the active pool remains strongly disfavored. These preferences support the hypothesis that the different pharmacological activities of the two ligands can arise from ligand-dependent differences in the intrinsic activation free-energy landscape of CCR5, even in the absence of bound intracellular transducers. Transducer binding would be expected to further stabilize active-like conformations.

PSN and distance analyses show that these ligand-dependent preferences are accompanied by differences in the organization of the active-like pool. In [6P4]CCL5–CCR5, the TM3/TM6/TM7 core remains flexible and participates extensively in the inferred communication network. By contrast, in [5P7]CCL5–CCR5, close engagement of Y251^6×51^ by the chemokine N-terminus accompanies a more restricted arrangement of the neighboring W248^6×48^ region, which participates less in the metapath (Fig. 3A–G).

In our view, these findings refine earlier structural interpretations of [5P7]CCL5 antagonism. In the inactive [5P7]CCL5–CCR5 structure [6], the chemokine N-terminus makes no direct contact with Y251^6×51^, a feature proposed to explain its failure to induce the toggle-switch rearrangement associated with intracellular TM6 opening and receptor activation [36]. Our simulations extend this interpretation to the sparsely populated active-like pool. Here, [5P7]CCL5 does engage Y251^6×51^ (Fig. 3E), yet the Y251^6×51^–W248^6×48^ arrangement remains more constrained than in the superagonist-bound ensemble. Direct engagement of Y251^6×51^ is therefore compatible with antagonism when it restricts the conformational freedom of the neighboring activation core. A related mechanism has been described for maraviroc, which restricts Y251^6×51^ flexibility and stabilizes W248^6×48^ in inactive-like conformations [15, 36]. Our results suggest that [5P7]CCL5 acts on the same structural region in a conformation-dependent manner: its N-terminus makes no direct contact with Y251^6×51^ in the inactive structure but engages it more closely within the active-like pool, where this engagement is associated with a restricted TM3/TM6/TM7 core. We propose that the constraints around Y251^6×51^ and W248^6×48^ limit the ability of [5P7]CCL5 to stabilize the flexible, allosterically connected active-like ensemble favored by [6P4]CCL5.

This interpretation, together with the network participation of the toggle-switch region, motivated us to simulate [6P4]CCL5-bound Y251A using the same OneOPES strategy. The mutation redistributes the low-free-energy ensemble toward smaller TM6 openings and alters the conformational preferences of intracellular TM6, ICL2, and H8 (Fig. 4). Perturbing Y251^6×51^ therefore affects receptor organization beyond CRS2, extending to the intracellular coupling surface.

Experimental characterization revealed that the Y251A substitution has selective functional consequences on CCR5: [6P4]CCL5 retained a robust calcium response, whereas arrestin-2 recruitment efficacy was reduced by approximately 90% (Fig. 5C,D). This is in line with the observation by Steen et al. that CCL3- and CCL5-induced arrestin recruitment is lost on Y251A, while G*α*i signaling is preserved [37]. Our simulations suggest a possible conformational basis. Y251A alters the conformational preferences of TM6, ICL2, and H8 (Fig. 4), and TM6 and the intracellular loops act as selectivity elements that determine which transducer can engage [38]. This may favor receptor conformations compatible with G-protein coupling but not with arrestin engagement.

Arrestins engage GPCRs through both the phosphorylated receptor tail and the activated transmembrane core [39, 38]. For CCR5, arrestin-2 recruitment depends strongly on C-terminal phosphorylation, with core engagement making a smaller but detectable contribution [40, 41]. G protein-coupled receptor kinases 2 and 3 (GRK2/3) make the larger contribution to [6P4]CCL5-driven arrestin recruitment, although GRK5/6 can compensate in their absence [42], and GRK2/3 recruitment is promoted by G*βγ* released during G-protein activation [38]. The robust calcium response retained by Y251A therefore makes a major loss of GRK2/3 recruitment through impaired G-protein activation unlikely. Together with the altered TM6, ICL2, and H8 conformations observed in our simulations (Fig. 4), this points to defective arrestin engagement with the receptor core as the most likely basis of the phenotype. A contribution from altered receptor phosphorylation cannot be excluded and could be tested directly by comparing phosphosite occupancy on WT and Y251A.

Binding affinity was reduced for both chemokines (approximately 7-fold for [5P7]CCL5 and 11-fold for [6P4]CCL5; Fig. 5A,B), consistent with a role for Y251^6×51^ in chemokine recognition. Simulations place water-mediated contacts between the N-terminal pyroglutamate and Y251^6×51^ in the [6P4]CCL5 complex, and similar water networks were modeled in the [5P7]CCL5 crystal structure [7].

Together, these findings establish a mechanistic role for the Y251^6×51^–W248^6×48^ region as a ligand-sensitive control point linking chemokine recognition to CCR5 activation and signaling selectivity, extending earlier structural and mutational observations [36, 37]. Across ligand-dependent free-energy landscapes and communication networks, perturbation of this region reshaped receptor conformational preferences from CRS2 to the intracellular coupling surface and selectively impaired arrestin-2 recruitment while preserving a robust calcium response.

## 4 Materials and methods

### 4.1 System Preparation

MD simulations were based on experimentally determined CCR5 structures in inactive and active conformations. The inactive state was obtained from the X-ray crystal structure of the [5P7]CCL5–CCR5 complex (PDB ID: 5UIW [6]), and the active state from the cryo-EM structure of the [6P4]CCL5–CCR5–Gi complex (PDB ID: 7O7F [7]). For the inactive ligand-bound model, the crystal coordinates of the GPCR and the chemokine were used after reverting all mutations to the wild-type sequence and reconstructing the missing intracellular loop 3 (ICL3) using Modeller 10.3 [43], with the active-state cryo-EM structure used as a template. The apo-inactive model was derived from the same crystal structure by removing [5P7]CCL5. The active-state model was truncated to residues 16–313^8×59^ (GPCRdb numbering in superscript) [35] to ensure identical residue coverage to the inactive model. All systems were prepared using CHARMM-GUI [44]. The N-terminus was capped with an acetyl group. Each receptor was embedded in a POPC/cholesterol bilayer at a 4:1 molar ratio, solvated with the TIP4PD water model [45] and salinity of 0.15 M NaCl. The Amber ff19SB force field [46] was applied to the protein, and Lipid21 [47] to the lipids. The nonstandard residue pyroglutamate (pQ) present in [6P4]CCL5 was parameterised separately using the PlayMolecule toolkit [48]. GAFF2 was used for initial parameter assignment. Partial charges were derived using the AM1-BCC scheme, and dihedral parameters were refined using the ANI-2x model [49, 50]. Equilibration was performed using the MD engine GROMACS 2023 [51] following the standard CHARMM-GUI protocol, consisting of NVT thermalisation followed by six NPT stages with progressively reduced positional restraints on protein and lipid atoms. Temperature was maintained at 300 K using a V-rescale thermostat with coupling constants of 1.0 ps for all components [52]. Pressure was controlled at 1 atm using a semi-isotropic C-rescale barostat with a coupling constant of 5.0 ps [53]. Van der Waals interactions were truncated at a distance of 10 Å, while electrostatics were treated using the particle–mesh Ewald (PME) method with a 10 Å real-space cutoff. The Verlet cutoff scheme was used to determine the neighbour lists for pairwise nonbonded interactions.

### 4.2 OneOPES Enhanced Sampling Protocol

To sample CCR5’s activation, we employed OneOPES, a replica-exchange-based sampling scheme based upon the enhanced sampling method “On-the-fly Probability Enhanced Sampling” (OPES) in its “Explore” variant [54, 55, 56]. In OneOPES, different independent bias potentials are applied to selected CVs crucial to GPCR activation, whereas a thermal ramp is applied across 8 replicas to facilitate state transitions by exchanging configurations. The replicas are divided into two groups, i.e. a convergence-focused replica (replica 0) and seven exploratory replicas (replicas 1-7). All replicas shared an OPES Explore layer acting on the main CV. Replicas 1-7 were progressively heated (up to 335 K) and further accelerated with additional auxiliary CVs. The main CV is a path CV describing CCR5 activation between the inactive and active states [31], constructed as described in the SI Appendix (S1). To describe local side-chain rearrangements, we included several auxiliary CVs in replicas 1–7. Each CV was defined as a distance between side chains of residues belonging to canonical GPCR microswitches and were grouped according to conserved class-A motifs, as NPxxY, DRY, and PIF (PIY in CCR5).

In addition, our GPCR-dedicated sampling scheme foresees the hydration of the cytoplasmic cavity, as recent studies have shown that water coordination at specific sites can be critical for lowering the activation free-energy barrier [57, 58, 59, 60, 61]. In the case of GPCR, this choice is further supported by NMR evidence indicating that the YY -motif is stabilized through a water-mediated interaction [62]. For a detailed description of the employed CVs and how they have been distributed across the OneOPES replicas, please refer to Fig. S2 and Tab. S1.

Replica exchanges were attempted every 5000 integration steps using a Metropolis criterion. All replicas applied the same OPES Explore bias on the path CV with a barrier height of 100 kJmol*^−^*^1^ and a deposition stride (PACE) of 50000 steps. Exploratory replicas (1–7) included additional OPES Explore layers on the auxiliary CVs (MultiCV) with a barrier height of 3 kJmol*^−^*^1^ and a PACE of 100000 steps. The temperature schedule for the MultiT replicas was: 300–301 K (replica 1), 300–303 K (replica 2), 300–306 K (replica 3), 300–310 K (replica 4), 300–317 K (replica 5), 300–325 K (replica 6), and 300–335 K (replica 7). All OneOPES simulations were performed with GROMACS 2023 patched with PLUMED 2.9 [51, 63].

### 4.3 Protein Structure Network Analysis

Protein Structure Network (PSN) analysis was performed on 1 *µ*s unbiased MD trajectories initiated from representative inactive- and active-like conformational pools of apo CCR5 and the two chemokine-bound complexes using the PSNtools package and the WebPSN server [34, 30, 64].

A key advantage of this design is that ligand effects are assessed within matched conformational pools. Because the free-energy landscape provides both inactive- and active-like structures for each ligand, network comparisons are performed within equivalent regions of the activation landscape, isolating ligand-dependent reorganisation of network connectivity. This circumvents the common limitation of PSN analyses in which antagonist-bound inactive states are compared to agonist-bound active states, a comparison often dominated by global rearrangements associated with intracellular cavity opening upon activation.

### 4.4 Chemokines and Fluorescent Labeling

[5P7]CCL5 and [6P4]CCL5 were produced by Fmoc solid-phase peptide synthesis [65]. After cleavage, peptides were precipitated in ether and folded in a glutathione redox buffer (2 M guanidine hydrochloride, 0.1 M Tris, 0.5 mM reduced glutathione, 0.3 mM oxidized glutathione, 10 mM methionine, pH 8.0). Purity and integrity were verified by analytical reversed-phase HPLC and mass spectrometry. Fluorescent derivatives of both chemokines were generated by synthesizing variants carrying a C-terminal azido-lysine residue, followed by coupling of an excess of TAMRA-PEG4-DBCO (Sigma-Aldrich, 760773) to the azido-lysine side chain. Excess dye was removed using 10 kDa cutoff centrifugal filters (Amicon Ultra-0.5, Millipore, UFC5010).

### 4.5 Plasmids, Cell Lines, and Stable Cell Populations

HEK293T cells (ATCC, CRL-3216) were cultured in DMEM supplemented with 10% fetal bovine serum and 1% penicillin–streptomycin at 37 *^◦^*C and 5% CO_2_. Lentiviral transfer plasmids were FUGW-CCR5, FUGW-CCR5-Rluc8, and FUGW-YFP-Arr2; the reporter constructs were described previously [40]. FUGW-CCR5.Y251A and FUGW-CCR5.Y251A-Rluc8 were synthesized and subcloned by GenScript.

Stable populations expressing WT CCR5 or CCR5.Y251A (HEK-CCR5 and HEK-Y251A, respectively) were generated by lentiviral transduction using the packaging plasmids psPAX2 and pMD2.G (Addgene), followed by fluorescence-activated cell sorting (FACS) on a BD FACSAria Fusion to enrich cells with high surface CCR5 expression using an Alexa Fluor 647-conjugated anti-CCR5 antibody (clone HEK/1/85a, Bio-Rad).

For arrestin-2 recruitment assays, parental HEK293T cells were first transduced with FUGW-YFP-Arr2 and a high-YFP-expressing population was isolated by FACS. This population was subsequently transduced with FUGW-CCR5-Rluc8 or FUGW-CCR5.Y251A-Rluc8 and sorted for surface CCR5 expression, generating the HEK-CCR5-Rluc8 and HEK-Y251A-Rluc8 reporter populations. Parental HEK293T cells were used as controls where indicated.

### 4.6 Surface Expression Measurements

Surface receptor levels were measured by flow cytometry. Cells were detached with 1 mM EDTA in PBS, and 1.25 *×* 10^5^ cells per well were incubated in 96-well V-bottom plates (Costar, 3357) with Alexa Fluor 647-conjugated anti-CCR5 antibody (clone HEK/1/85a, Bio-Rad, MCA2175A647; final dilution 1:400) in FACS buffer (PBS, 1 mM EDTA, 1% BSA) for 1 h at 4 *^◦^*C. Cells were washed twice in FACS buffer and stained with 7-AAD for viability. Fluorescence was acquired on a CytoFLEX flow cytometer (Beckman Coulter), with 10^4^ events collected per sample. Median fluorescence intensity (MFI) was determined for anti-CCR5 staining after gating on viable single cells; YFP fluorescence was also measured in the Arr2 reporter populations. Relative surface expression of Y251A versus WT CCR5 was calculated after subtraction of parental-cell background as (MFI_Y251A *−* MFI_parental)/(MFI_WT *−* MFI_parental). Individual surface-expression measurements are provided in SI Appendix, Table S2.

### 4.7 Saturation Binding Assays

Cells were detached with 1 mM EDTA, and 1 *×* 10^5^ cells per well were incubated in 96-well V-bottom plates with TAMRA-labeled [5P7]CCL5 or [6P4]CCL5 in FACS buffer for 1 h at 4 *^◦^*C. Ligand concentrations ranged from 0.4 to 115 nM in 2.6-fold steps, with an additional 0.14 nM concentration included in two of the three independent experiments for each ligand, together with no-ligand controls. Each condition was measured in technical triplicate using HEK-CCR5, HEK-Y251A, and parental HEK293T cells. Cells were washed twice in FACS buffer and stained with 7-AAD for viability. TAMRA fluorescence was acquired on a CytoFLEX flow cytometer (Beckman Coulter), with 10^4^ events collected per well after gating on viable single cells. Specific binding was calculated by subtracting the no-ligand signal from each sample and subsequently subtracting the corresponding signal measured in parental HEK293T cells at the same ligand concentration.

### 4.8 Calcium Flux Assays

HEK-CCR5 and HEK-Y251A cells were detached with 1 mM EDTA and seeded at 1.5 *×* 10^4^ cells per well in 20 *µ*L in black, clear-bottom 384-well plates (Corning, 3770) and cultured overnight at 37 *^◦^*C. Cells were loaded with Fluo-8 (Screen Quest Fluo-8 No Wash Calcium Assay Kit, AAT Bioquest, 36316) for 45 min at 37 *^◦^*C according to the manufacturer’s instructions, bringing the volume to 40 *µ*L per well. Fluorescence (excitation 490 nm, emission 525 nm) was recorded using an FDSS *µ*Cell instrument (Hamamatsu), with readings every 0.5 s. After a 1-min baseline, 10 *µ*L of 5*×* concentrated chemokine in assay buffer (1*×* HBSS, 0.1% BSA, 20 mM HEPES) was added, and fluorescence was recorded for 5 min. Final chemokine concentrations were 0.06, 0.1, 0.4, 1.0, 2.5, 6.6, 17.1, 44.4, 115.4, and 300 nM, with buffer-only controls and four technical wells per condition. Fluorescence traces were normalized to the mean pre-injection baseline of each well (F/F_0_) and smoothed using a Savitzky–Golay filter (11-point window, third-order polynomial). The response was calculated as the maximum fluorescence after the first 10 post-injection readings minus the minimum fluorescence within those first 10 readings, to minimize the contribution of the injection-associated fluorescence artifact. No blank subtraction was applied. Data were processed using an in-house Python script (available upon request).

### 4.9 Arr2 BRET Assays

HEK-CCR5-Rluc8 and HEK-Y251A-Rluc8 reporter cells were detached with 1 mM EDTA and seeded at 1.5 *×* 10^4^ cells per well in 30 *µ*L phenol red-free DMEM containing 4.5 g/L glucose, GlutaMAX, 10% FBS, and 1% penicillin–streptomycin in black, clear-bottom 384-well plates (Corning, 3770), and cultured overnight. Measurements were performed at 37 *^◦^*C using an FDSS *µ*Cell instrument, with readings every 2.5 s. After a 1 min baseline recording, 10 *µ*L of 4*×* coelenterazine h (Carbosynth, FC36332; 80 *µ*M) in BRET buffer (0.14 M NaCl, 6 mM KCl, 2 mM MgSO_4_, 15 mM HEPES, 1 g/L glucose, 1% BSA) was added to give a final concentration of 20 *µ*M, and signals were recorded for 15 min. Cells were then stimulated by addition of 10 *µ*L of 5*×* chemokine or buffer prepared in BRET buffer containing 20 *µ*M coelenterazine h (final concentration unchanged), and emission at 479 nm (Rluc8) and 540 nm (YFP) was recorded for 10 min. Final chemokine concentrations were the same as those used for calcium flux assays, with four technical replicate wells per condition.

The BRET ratio was calculated as the 540 nm/479 nm emission ratio; values were set to zero when the 479 nm signal was below 2500 counts. For each well, the mean pre-ligand BRET ratio was subtracted, followed at each time point by subtraction of the mean buffer-only curve for the corresponding cell line. Negative values were set to zero and the resulting traces were smoothed using a Savitzky–Golay filter (21 points, third-order polynomial). Arrestin-2 recruitment was quantified as the area under the resulting ΔBRET curve (AUC) over the 10 min following ligand addition.

### 4.10 Data Analysis

Data were analyzed in GraphPad Prism 11. Concentration–response curves were fitted using a three-parameter model (log[agonist] versus response) with the Hill slope fixed at 1.

Binding data were fitted with Bottom constrained to 0 and Top free and normalized to the fitted Top; data from the three independent experiments were treated as replicates in the aggregate fit. For calcium and BRET experiments, WT [6P4]CCL5 data were first fitted with Bottom free to determine the response span (Top *−* Bottom). For calcium experiments, technical replicates were averaged at each ligand concentration and the corresponding vehicle response was subtracted. For BRET experiments, AUC values calculated as described above were averaged across technical replicates and the corresponding vehicle-well AUC was subtracted. WT and Y251A calcium and BRET responses were then normalized to the WT response span from the corresponding experiment, and data from three independent experiments were fitted with Bottom constrained to 0. Independent experiments were performed on separately seeded assay plates.

EC_50_ values are reported with 95% confidence intervals, and fold changes were calculated as ratios of the fitted EC_50_ values. No EC_50_ was determined for [5P7]CCL5 because no detectable signal was obtained in either the calcium or BRET assay. Individual experiments are presented in SI Appendix, Table S3, and per-experiment fits are shown in SI Appendix, Figs. S15–S17.

## Author Contributions

Conceptualization: R.F., S.A., O.H., F.L.G.; Methodology: R.F., S.A., C.B., O.H.; Investigation: R.F., C.B.; Formal analysis: R.F., C.B.; Visualization: R.F., C.B., S.A., O.H.; Writing – original draft: R.F.; Writing – review & editing: R.F., S.A., O.H., F.L.G.; Supervision: S.A., O.H., F.L.G.; Funding acquisition: O.H., F.L.G.

## Data and code availability

The OneOPES enhanced sampling simulation input files are available on GitHub at the link https://github.com/saureli/CCR5_activation and on the public repository PLUMED-NEST https://www.plumed-nest.org/eggs/26/020/. The script requires PLUMED [63], version 2.9 or later. The enhanced sampling simulations are run with GROMACS 2023 [51].

## Acknowledgments

This work received financial support from the Swiss National Science Foundation (project numbers: 200021_204795 and CR00-5-239843 to F.L.G; 310030_184828, and 320030_231524 to O.H.). We acknowledge the Swiss National Supercomputing Centre for providing computational resources on the Piz Daint and Alps supercomputers (project IDs: s1274, lp84, and lp166). We thank Nicola Piasentin for his help in optimizing simulation performance on the CSCS Alps supercomputer.

## References

[1] Catherine E. Hughes and Robert J. B. Nibbs. A guide to chemokines and their receptors. The Febs Journal, 285(16):2944–2971, August 2018.

[2] William I. Weis and Brian K. Kobilka. The Molecular Basis of G Protein–Coupled Receptor Activation. Annual Review of Biochemistry, 87(1):897–919, June 2018.

[3] Donatella Aldinucci and Alfonso Colombatti. The inflammatory chemokine CCL5 and cancer progression. Mediators of Inflammation, 2014:292376, 2014.

[4] Guillaume Martin-Blondel, David Brassat, Jan Bauer, Hans Lassmann, and Roland S. Liblau. CCR5 blockade for neuroinflammatory diseases — beyond control of HIV. Nature Reviews Neurology, 12(2):95– 105, February 2016.

[5] Polina Isaikina, Ching-Ju Tsai, Ivana Petrovic, Marco Rogowski, Alexandra Meng Dürr, and Stephan Grzesiek. Preparation of a stable CCL5·CCR5·Gi signaling complex for Cryo-EM analysis. In Methods in Cell Biology, volume 169, pages 115–141. Elsevier, 2022.

[6] Yi Zheng, Gye Won Han, Ruben Abagyan, Beili Wu, Raymond C. Stevens, Vadim Cherezov, Irina Kufareva, and Tracy M. Handel. Structure of CC Chemokine Receptor 5 with a Potent Chemokine Antagonist Reveals Mechanisms of Chemokine Recognition and Molecular Mimicry by HIV. Immunity, 46(6):1005–1017.e5, June 2017.

[7] Polina Isaikina, Ching-Ju Tsai, Nikolaus Dietz, Filip Pamula, Anne Grahl, Kenneth N. Goldie, Ramon Guixà-González, Camila Branco, Marianne Paolini-Bertrand, Nicolas Calo, Fabrice Cerini, Gebhard F. X. Schertler, Oliver Hartley, Henning Stahlberg, Timm Maier, Xavier Deupi, and Stephan Grzesiek. Structural basis of the activation of the CC chemokine receptor 5 by a chemokine agonist. Science Advances, 7(25):eabg8685, June 2021.

[8] Hubert Gaertner, Fabrice Cerini, Jean-Michel Escola, Gabriel Kuenzi, Astrid Melotti, Robin Offord, Irène Rossitto-Borlat, Rebecca Nedellec, Janelle Salkowitz, Guy Gorochov, Donald Mosier, and Oliver Hartley. Highly potent, fully recombinant anti-HIV chemokines: reengineering a low-cost microbicide. Proceedings of the National Academy of Sciences of the United States of America, 105(46):17706–17711, November 2008.

[9] Daniel Hilger. The role of structural dynamics in GPCR-mediated signaling. The FEBS Journal, 288(8):2461–2489, 2021. _eprint: https://febs.onlinelibrary.wiley.com/doi/pdf/10.1111/febs.15841.

[10] Paolo Conflitti, Edward Lyman, Mark S. P. Sansom, Peter Hildebrand, Hugo Gutiérrez-de Terán, Paolo Carloni, T. Bertie Ansell, Yuan Shuguang, Patrick Barth, Anne S. Robinson, Christopher G. Tate, David Gloriam, Stephan Grzesiek, Matthew T. Eddy, Scott Prosser, and Vittorio Limongelli. Functional dynamics of G protein coupled receptors reveal new routes for drug discovery. Nature reviews. Drug discovery, 24(4):251–275, April 2025.

[11] Arthur Radoux-Mergault, Lucie Oberhauser, Simone Aureli, Francesco Luigi Gervasio, and Miriam Stoeber. Subcellular location defines GPCR signal transduction. Science Advances, 9(16):eadf6059, April 2023.

[12] Romain Gasser, Philippe Colin, Célien Jacquemard, Théo Montagné, Zhicheng Zhou, Véronique Pons, Evi Kostenis, Céline Galés, Esther Kellenberger, and Bernard Lagane. Targeting of specific CCR5-G protein complexes underlies biased signaling by HIV-1 envelope glycoproteins. Cell Communication and Signaling, 23(1):505, November 2025.

[13] Célien Jacquemard, Florian Koensgen, Philippe Colin, Bernard Lagane, and Esther Kellenberger. Modeling of CCR5 Recognition by HIV-1 gp120: How the Viral Protein Exploits the Conformational Plasticity of the Coreceptor. Viruses, 13(7):1395, July 2021.

[14] Berna Dogan and Serdar Durdağı. Investigating the Effect of GLU283 Protonation State on the Conformational Heterogeneity of CCR5 by Molecular Dynamics Simulations. Journal of Chemical Information and Modeling, 64(21):8283–8298, November 2024.

[15] Guillermo Goode-Romero and Laura Dominguez. Computational study of the structural ensemble of CC chemokine receptor type 5 (CCR5) and its interactions with different ligands. PLOS ONE, 17(10):e0275269, October 2022.

[16] Ramin Ekhteiari Salmas, Mine Yurtsever, and Serdar Durdagi. Investigation of Inhibition Mechanism of Chemokine Receptor CCR5 by Micro-second Molecular Dynamics Simulations. Scientific Reports, 5(1):13180, August 2015.

[17] Pierre Calmet, Christophe Cullin, Sandra Cortès, Maylou Vang, Nada Caudy, Rim Baccouch, Jean Dessolin, Nada Taib Maamar, Sophie Lecomte, Bruno Tillier, and Isabel D. Alves. Cholesterol impacts chemokine CCR5 receptor ligand-binding activity. The FEBS Journal, 287(11):2367–2385, 2020. _eprint: https://febs.onlinelibrary.wiley.com/doi/pdf/10.1111/febs.15145.

[18] Daniele Di Marino, Paolo Conflitti, Stefano Motta, and Vittorio Limongelli. Structural basis of dimerization of chemokine receptors CCR5 and CXCR4. Nature Communications, 14(1):6439, October 2023.

[19] Fuhui Zhang, Yuan Yuan, Haiyan Li, Liting Shen, Yanzhi Guo, Zhining Wen, and Xuemei Pu. Using accelerated molecular dynamics simulation to shed light on the mechanism of activation/deactivation upon mutations for CCR5. RSC Advances, 8(66):37855–37865, 2018.

[20] Jean-Pierre Vilardaga, Moritz Bünemann, Cornelius Krasel, Mariàn Castro, and Martin J. Lohse. Measurement of the millisecond activation switch of G protein–coupled receptors in living cells. Nature Biotechnology, 21(7):807–812, July 2003.

[21] Jérôme Hénin, Tony Lelièvre, Michael R. Shirts, Omar Valsson, and Lucie Delemotte. Enhanced Sampling Methods for Molecular Dynamics Simulations [Article v1.0]. Living Journal of Computational Molecular Science, 4(1):1583–1583, December 2022. Number: 1.

[22] Alessandro Laio and Francesco L. Gervasio. Metadynamics: a method to simulate rare events and reconstruct the free energy in biophysics, chemistry and material science. Reports on Progress in Physics, 71(12):126601, November 2008.

[23] Thorben Fröhlking, Simone Aureli, and Francesco Luigi Gervasio. Learning committor-consistent collective variables. Nature Computational Science, 5(7):520–521, July 2025.

[24] Giovanni Bussi and Alessandro Laio. Using metadynamics to explore complex free-energy landscapes. Nature Reviews Physics, 2(4):200–212, March 2020.

[25] Shalini Awasthi and Nisanth N. Nair. Exploring high-dimensional free energy landscapes of chemical reactions. WIREs Computational Molecular Science, 9(3):e1398, 2019. _eprint: https://wires.onlinelibrary.wiley.com/doi/pdf/10.1002/wcms.1398.

[26] Kai Zhu, Enrico Trizio, Jintu Zhang, Renling Hu, Linlong Jiang, Tingjun Hou, and Luigi Bonati. Enhanced Sampling in the Age of Machine Learning: Algorithms and Applications. Chemical Reviews, 126(1):671–713, January 2026.

[27] Valerio Rizzi, Simone Aureli, Narjes Ansari, and Francesco Luigi Gervasio. OneOPES, a Combined Enhanced Sampling Method to Rule Them All. Journal of Chemical Theory and Computation, 19(17):5731– 5742, August 2023.

[28] Simone Aureli, Valerio Rizzi, Nicola Piasentin, and Francesco Luigi Gervasio. Enhanced Sampling and Tailored Collective Variables Yield Reproducible Free Energy Landscapes of Beta-1 Adrenergic Receptor Activation. Journal of Chemical Theory and Computation, 21(15):7687–7700, August 2025.

[29] Simone Aureli, Nicola Piasentin, Thorben Fröhlking, Valerio Rizzi, and Francesco Luigi Gervasio. A Transferable and Robust Computational Framework for Class A GPCR Activation Free Energies. The Journal of Physical Chemistry Letters, 17(10):2974–2983, March 2026.

[30] Angelo Felline, Michele Seeber, and Francesca Fanelli. PSNtools for standalone and web-based structure network analyses of conformational ensembles. Computational and Structural Biotechnology Journal, 20:640–649, January 2022.

[31] Davide Branduardi, Francesco Luigi Gervasio, and Michele Parrinello. From A to B in free energy space. The Journal of Chemical Physics, 126(5):054103, February 2007.

[32] Ladislav Hovan, Federico Comitani, and Francesco L. Gervasio. Defining an Optimal Metric for the Path Collective Variables. Journal of Chemical Theory and Computation, 15(1):25–32, January 2019.

[33] Davide Provasi, Marta Camacho Artacho, Ana Negri, Juan Carlos Mobarec, and Marta Filizola. Ligand-Induced Modulation of the Free-Energy Landscape of G Protein-Coupled Receptors Explored by Adaptive Biasing Techniques. PLOS Computational Biology, 7(10):e1002193, October 2011.

[34] Angelo Felline, Michele Seeber, and Francesca Fanelli. webPSN v2.0: a webserver to infer fingerprints of structural communication in biomacromolecules. Nucleic Acids Research, 48(W1):W94–W103, July 2020.

[35] Vignir Isberg, Chris de Graaf, Andrea Bortolato, Vadim Cherezov, Vsevolod Katritch, Fiona H. Marshall, Stefan Mordalski, Jean-Philippe Pin, Raymond C. Stevens, Gerrit Vriend, and David E. Gloriam. Generic GPCR residue numbers – aligning topology maps while minding the gaps. Trends in Pharmacological Sciences, 36(1):22–31, January 2015.

[36] Hui Zhang, Kun Chen, Qiuxiang Tan, Qiang Shao, Shuo Han, Chenhui Zhang, Cuiying Yi, Xiaojing Chu, Ya Zhu, Yechun Xu, Qiang Zhao, and Beili Wu. Structural basis for chemokine recognition and receptor activation of chemokine receptor CCR5. Nature Communications, 12(1):4151, July 2021.

[37] Anne Steen, Stefanie Thiele, Dong Guo, Lærke S. Hansen, Thomas M. Frimurer, and Mette M. Rosenkilde. Biased and Constitutive Signaling in the CC-chemokine Receptor CCR5 by Manipulating the Interface between Transmembrane Helices 6 and 7 *. Journal of Biological Chemistry, 288(18):12511– 12521, May 2013.

[38] Ningyang Xu, Edwin Legall, Roger H. Johnson, Lan Zhu, and Wei Liu. Elucidating biased signaling in class A GPCRs. Trends in Pharmacological Sciences, 46(12):1190–1208, December 2025.

[39] Qian He, Li-Hua Zhao, and H. Eric Xu. Arrestins as programmable integrators of GPCR signaling: structural microstates, spatiotemporal logic, and therapeutic control. Cell Discovery, 12(1):61, August 2026.

[40] Elsa Martins, Hellena Brodier, Irène Rossitto-Borlat, Ilke Ilgaz, Mélanie Villard, and Oliver Hartley. Arrestin Recruitment to C-C Chemokine Receptor 5: Potent C-C Chemokine Ligand 5 Analogs Reveal Differences in Dependence on Receptor Phosphorylation and Isoform-Specific Recruitment Bias. Molecular Pharmacology, 98(5):599–611, November 2020.

[41] Polina Isaikina, Ivana Petrovic, Roman P. Jakob, Parishmita Sarma, Ashutosh Ranjan, Minakshi Baruah, Vineet Panwalkar, Timm Maier, Arun K. Shukla, and Stephan Grzesiek. A key GPCR phosphorylation motif discovered in arrestin2·CCR5 phosphopeptide complexes. Molecular Cell, 83(12):2108–2121.e7, June 2023.

[42] Siyi Gu, Svetlana Maurya, Alexis Lona, Leire Borrega Roman, Catherina Salanga, David J. Gonzalez, Irina Kufareva, and Tracy M. Handel. Traffic control: Mechanisms of ligand-specific internalization and intracellular distribution of CCR5. Molecular Pharmacology, 107(4):100020, April 2025.

[43] András Fiser and Andrej Šali. Modeller: Generation and Refinement of Homology-Based Protein Structure Models. In Methods in Enzymology, volume 374 of Macromolecular Crystallography, Part D, pages 461–491. Academic Press, January 2003.

[44] Jumin Lee, Xi Cheng, Jason M. Swails, Min Sun Yeom, Peter K. Eastman, Justin A. Lemkul, Shuai Wei, Joshua Buckner, Jong Cheol Jeong, Yifei Qi, Sunhwan Jo, Vijay S. Pande, David A. Case, Charles L. III Brooks, Alexander D. Jr. MacKerell, Jeffery B. Klauda, and Wonpil Im. CHARMM-GUI Input Generator for NAMD, GROMACS, AMBER, OpenMM, and CHARMM/OpenMM Simulations Using the CHARMM36 Additive Force Field. Journal of Chemical Theory and Computation, 12(1):405–413, January 2016.

[45] Stefano Piana, Alexander G. Donchev, Paul Robustelli, and David E. Shaw. Water Dispersion Interactions Strongly Influence Simulated Structural Properties of Disordered Protein States. The Journal of Physical Chemistry B, 119(16):5113–5123, April 2015.

[46] Chuan Tian, Koushik Kasavajhala, Kellon A. A. Belfon, Lauren Raguette, He Huang, Angela N. Migues, John Bickel, Yuzhang Wang, Jorge Pincay, Qin Wu, and Carlos Simmerling. ff19SB: Amino-Acid-Specific Protein Backbone Parameters Trained against Quantum Mechanics Energy Surfaces in Solution. Journal of Chemical Theory and Computation, 16(1):528–552, January 2020.

[47] Callum J. Dickson, Ross C. Walker, and Ian R. Gould. Lipid21: Complex Lipid Membrane Simulations with AMBER. Journal of Chemical Theory and Computation, 18(3):1726–1736, March 2022.

[48] Mariona Torrens-Fontanals, Panagiotis Tourlas, Stefan Doerr, and Gianni De Fabritiis. PlayMolecule Viewer: A Toolkit for the Visualization of Molecules and Other Data. Journal of Chemical Information and Modeling, 64(3):584–589, February 2024.

[49] Araz Jakalian, David B. Jack, and Christopher I. Bayly. Fast, efficient generation of high-quality atomic charges. AM1-BCC model: II. Parameterization and validation. Journal of Computational Chemistry, 23(16):1623–1641, December 2002.

[50] Christian Devereux, Justin S. Smith, Kate K. Huddleston, Kipton Barros, Roman Zubatyuk, Olexandr Isayev, and Adrian E. Roitberg. Extending the Applicability of the ANI Deep Learning Molecular Potential to Sulfur and Halogens. Journal of Chemical Theory and Computation, 16(7):4192–4202, July 2020.

[51] Mark James Abraham, Teemu Murtola, Roland Schulz, Szilárd Páll, Jeremy C. Smith, Berk Hess, and Erik Lindahl. GROMACS: High performance molecular simulations through multi-level parallelism from laptops to supercomputers. SoftwareX, 1-2:19–25, September 2015.

[52] Giovanni Bussi, Davide Donadio, and Michele Parrinello. Canonical sampling through velocity rescaling. The Journal of Chemical Physics, 126(1):014101, January 2007.

[53] Mattia Bernetti and Giovanni Bussi. Pressure control using stochastic cell rescaling. The Journal of Chemical Physics, 153(11):114107, September 2020.

[54] Michele Invernizzi and Michele Parrinello. Rethinking Metadynamics: From Bias Potentials to Probability Distributions. The Journal of Physical Chemistry Letters, 11(7):2731–2736, April 2020.

[55] Michele Invernizzi, Pablo M. Piaggi, and Michele Parrinello. Unified Approach to Enhanced Sampling. Physical Review X, 10(4):041034, November 2020.

[56] Michele Invernizzi and Michele Parrinello. Exploration vs Convergence Speed in Adaptive-Bias Enhanced Sampling. Journal of Chemical Theory and Computation, 18(6):3988–3996, June 2022.

[57] Valerio Rizzi, Luigi Bonati, Narjes Ansari, and Michele Parrinello. The role of water in host-guest interaction. Nature Communications, 12(1):93, January 2021.

[58] Maurice Karrenbrock, Alberto Borsatto, Valerio Rizzi, Dominykas Lukauskis, Simone Aureli, and Francesco Luigi Gervasio. Absolute Binding Free Energies with OneOPES. The Journal of Physical Chemistry Letters, 15(39):9871–9880, October 2024.

[59] Xinyue Ding, Simone Aureli, Anand Vaithia, Pia Lavriha, Dina Schuster, Basavraj Khanppnavar, Xiaodan Li, Thorsten B. Blum, Paola Picotti, Francesco L. Gervasio, and Volodymyr M. Korkhov. Structural basis of connexin-36 gap junction channel inhibition. Cell Discovery, 10(1):68, June 2024.

[60] Pedro Febrer Martinez, Valerio Rizzi, Simone Aureli, and Francesco Luigi Gervasio. Host–Guest Binding Free Energies à la Carte: An Automated OneOPES Protocol. Journal of Chemical Theory and Computation, 20(22):10275–10287, November 2024.

[61] Marc Schulze, Tetiana Khakhula, Nicola Piasentin, Simone Aureli, Valerio Rizzi, and Francesco Luigi Gervasio. All you need is water: Converging ligand binding simulations with hydration collective variables. The Journal of Chemical Physics, 163(16):164111, October 2025.

[62] Anne Grahl, Layara Akemi Abiko, Shin Isogai, Timothy Sharpe, and Stephan Grzesiek. A high-resolution description of *β*1-adrenergic receptor functional dynamics and allosteric coupling from backbone NMR. Nature Communications, 11(1):2216, May 2020.

[63] Gareth A. Tribello, Massimiliano Bonomi, Davide Branduardi, Carlo Camilloni, and Giovanni Bussi. PLUMED 2: New feathers for an old bird. Computer Physics Communications, 185(2):604–613, February 2014.

[64] Francesca Fanelli, Angelo Felline, Francesco Raimondi, and Michele Seeber. Structure network analysis to gain insights into GPCR function. Biochemical Society Transactions, 44(2):613–618, April 2016.

[65] Marianne Paolini-Bertrand, Fabrice Cerini, Elsa Martins, Ilaria Scurci, and Oliver Hartley. Rapid and low-cost multiplex synthesis of chemokine analogs. Journal of Biological Chemistry, 293(49):19092–19100, December 2018.

