## Supplementary information for "Ligands and pathway-selective mutation reshape CCR5 activation landscapes"


#### Contents



| | |
| --- | --- |
| **Supplementary Information** | **2** |
| **S1 Supplementary Methods** | **2** |
| Construction of the Activation Path | 2 |
| OneOPES sampling scheme | 2 |
| **S2 Supplementary Results** | **4** |
| Sampling and free-energy reconstruction along the Activation Path | 4 |
| Microswitch ensembles capture ligand-specific coupling | 5 |
| Protein Structure Network and Metapath Representations | 8 |
| Metapath Comparisons Between Ligands | 11 |
| **S3 Supplementary Results: Y251A pharmacology (Fig. 5)** | **14** |
| Individual saturation binding experiments | 14 |
| Individual calcium experiments | 15 |
| Individual Arr2 BRET experiments | 16 |
| Surface expression and correction of maximal responses for receptor expression | 17 |
| Experiment provenance and individual-experiment values | 19 |
| Analysis notes | 20 |




[*]Correspondence: oliver.hartley@unige.ch
[†]Correspondence: francesco.gervasio@unige.ch

### Supplementary Information

### S1 Supplementary Methods

#### Construction of the Activation Path

To describe the large-scale conformational rearrangements associated with CCR5 activation, we constructed an RMSD-based path collective variable following the formalism introduced by Branduardi *et al.* [1]. An inactive-to-active transition was generated by steered molecular dynamics, and eight ordered conformations were selected along this transition following the procedure described by Hovan *et al.* [2]. These conformations define Activation Path (AP) tailored for CCR5 used throughout the enhanced-sampling simulations and subsequent analyses (Fig. S1).

For the structural comparison, conformations were aligned using the $C\alpha$ atoms of TM1–TM3, and RMSDs relative to the reference structures were calculated using the $C\alpha$ atoms of TM5–TM7 and helix 8 (Fig. S1). Each sampled conformation was assigned an AP value from its relative RMSD similarity to the eight ordered reference structures. AP was normalised between 0 and 1, with lower and higher values corresponding to the inactive and active ends of the reference path, respectively.

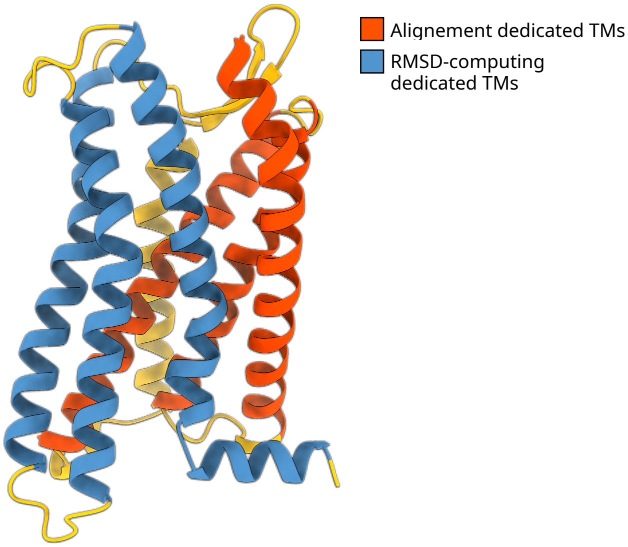


**Figure S1: Structural selections used to define the RMSD-based Activation Path.** CCR5 conformations were aligned using TM1–TM3 (orange), whereas RMSDs relative to the eight reference structures defining the Activation Path were calculated using TM5–TM7 and helix 8 (blue).

#### OneOPES sampling scheme

OneOPES simulations were performed for apo CCR5, [5P7]CCL5–CCR5, [6P4]CCL5–CCR5, and [6P4]CCL5–CCR5 Y251A. Three independent simulations were performed for each system, with each simulation comprising an eight-replica ladder.

The AP was biased in all eight replicas. Replica 0 contained only the AP bias and was used for the convergence-focused analysis, whereas replicas 1–7 included progressively additional auxiliary collective variables and elevated target temperatures. The distribution of collective variables and target temperatures across the replica ladder is reported in Table S1.

The auxiliary distance variables $D_1$–$D_7$ were defined as distances between centres associated with selected side chains. These variables describe local rearrangements involving conserved GPCR activation motifs. The hydration-related $W_{Y-Y}$ variable describes water coordination within the intracellular receptor cavity. The corresponding atomistic definitions are shown in Fig. S2.

**Table S1: Distribution of collective variables and target temperatures across the OneOPES replica ladder.** The Activation Path CV (AP) is biased in all replicas. Replica 0 contains only the AP bias, whereas replicas 1–7 progressively include the auxiliary distance CVs $D_1$–$D_7$, the hydration-related $W_{Y-Y}$ CV, and the indicated MultiT target temperatures. Each independent OneOPES simulation contains the complete eight-replica ladder shown here.

| **Replica** | **0** | **1** | **2** | **3** | **4** | **5** | **6** | **7** |
|---|---|---|---|---|---|---|---|---|
| **OPES Explore (main)** | AP | AP | AP | AP | AP | AP | AP | AP |
| **MultiCV 1** | — | $D_1$, $W_{Y–Y}$ | $D_1$, $W_{Y–Y}$ | $D_1$, $W_{Y–Y}$ | $D_1$, $W_{Y–Y}$ | $D_1$, $W_{Y–Y}$ | $D_1$, $W_{Y–Y}$ | $D_1$, $W_{Y–Y}$ |
| **MultiCV 2** | — | — | $D_2$, $W_{Y–Y}$ | $D_2$, $W_{Y–Y}$ | $D_2$, $W_{Y–Y}$ | $D_2$, $W_{Y–Y}$ | $D_2$, $W_{Y–Y}$ | $D_2$, $W_{Y–Y}$ |
| **MultiCV 3** | — | — | — | $D_3$, $W_{Y–Y}$ | $D_3$, $W_{Y–Y}$ | $D_3$, $W_{Y–Y}$ | $D_3$, $W_{Y–Y}$ | $D_3$, $W_{Y–Y}$ |
| **MultiCV 4** | — | — | — | — | $D_4$, $W_{Y–Y}$ | $D_4$, $W_{Y–Y}$ | $D_4$, $W_{Y–Y}$ | $D_4$, $W_{Y–Y}$ |
| **MultiCV 5** | — | — | — | — | — | $D_5$, $W_{Y–Y}$ | $D_5$, $W_{Y–Y}$ | $D_5$, $W_{Y–Y}$ |
| **MultiCV 6** | — | — | — | — | — | — | $D_6$, $W_{Y–Y}$ | $D_6$, $W_{Y–Y}$ |
| **MultiCV 7** | — | — | — | — | — | — | — | $D_7$, $W_{Y–Y}$ |
| **MultiT (target T)** | — | 301 K | 303 K | 306 K | 310 K | 317 K | 325 K | 335 K |

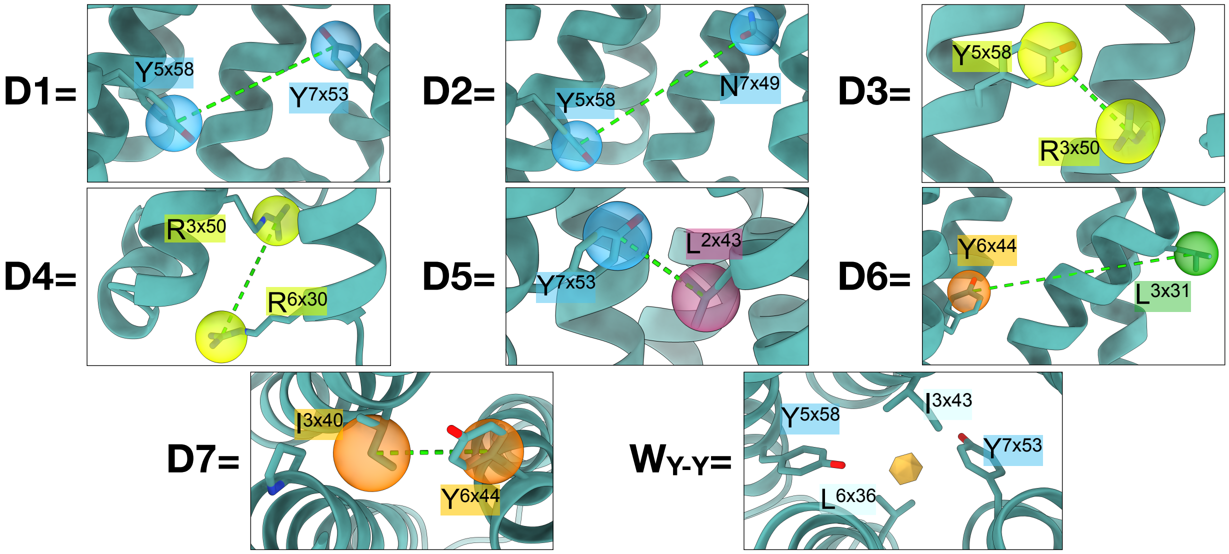


**Figure S2: Atomistic definitions of the auxiliary collective variables used in the OneOPES simulations.** For $D_1$–$D_7$, each collective variable describes a distance between centres associated with the indicated residue side chains. The position used for the hydration-related $W_{Y-Y}$ variable is represented by the yellow icosahedron.

### S2 Supplementary Results

#### Sampling and free-energy reconstruction along the Activation Path

Sampling of the AP by replica 0 is shown for the three independent simulations of each system in Fig. S3. AP values are plotted at 1-ns intervals and coloured according to the instantaneous OPES bias. These traces document the regions of the path visited during each independent simulation.

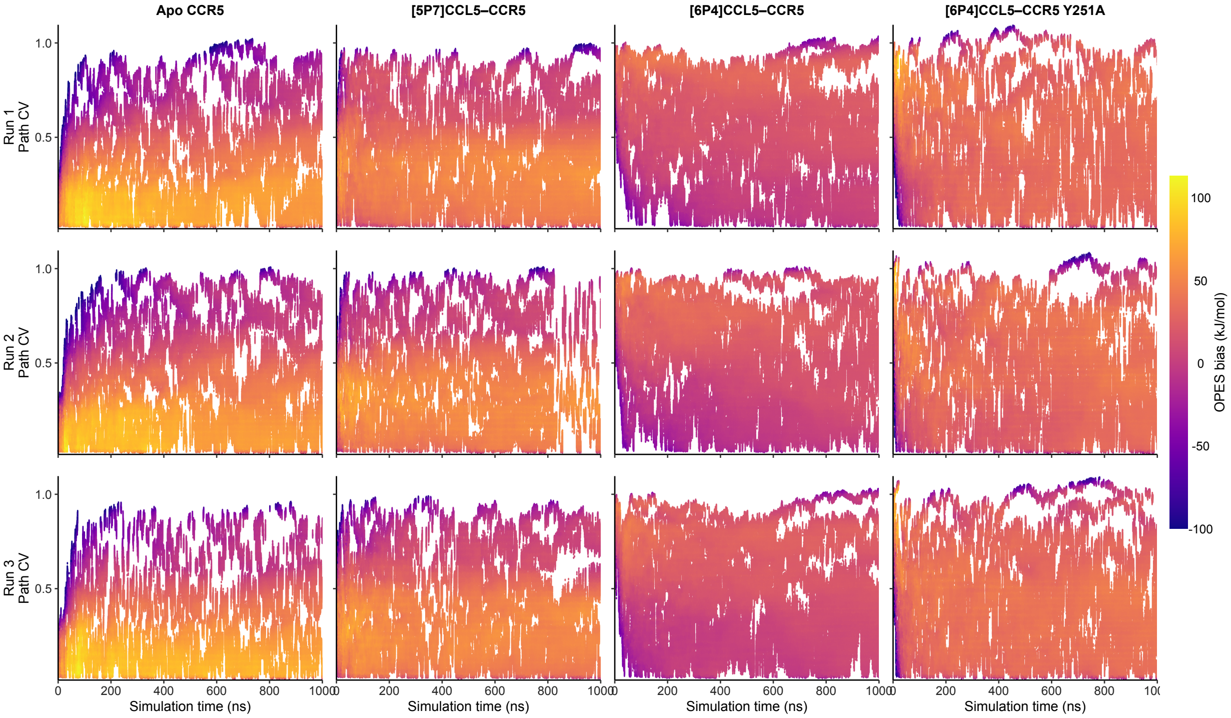


**Figure S3: Sampling of the Activation Path in independent OneOPES simulations.** AP values sampled by replica 0 are shown for the three independent simulations of apo CCR5, [5P7]CCL5–CCR5, [6P4]CCL5–CCR5, and [6P4]CCL5–CCR5 Y251A. Values are plotted at 1-ns intervals and coloured according to the instantaneous OPES bias acting on the AP.

Figure S4 connects the sampled configurations to the free-energy profiles reported in the main text. In panels A–D, configurations are projected according to their RMSDs from the inactive and active CCR5 endpoint structures. The eight reference structures defining the AP are superimposed, and the sampled configurations are coloured according to their AP value.

The endpoint-RMSD plane provides a compact representation of the sampled conformations relative to the two terminal structures. It is not the space in which AP is defined: AP is calculated from the relative similarity to all eight reference structures. The geometry and density of the projected point clouds are therefore not used to define the path or quantify the free-energy landscape.

Panels E–H show the same structural projections coloured according to the instantaneous OPES bias. Panels I–L compare the distributions accumulated under the bias with the corresponding reweighted distributions. Reweighting was performed from the applied OPES bias following the established OPES procedure, with weights normalised independently within each simulation before combining the three independent simulations with equal contribution. The resulting free-energy profiles along AP are shown in panels M–P.

The endpoint RMSDs used for panels A–H were calculated during post-processing at 10-ps intervals. AP values and the corresponding OPES bias were recorded every 1 ps; the traces in Fig. S3 are shown at 1-ns intervals.

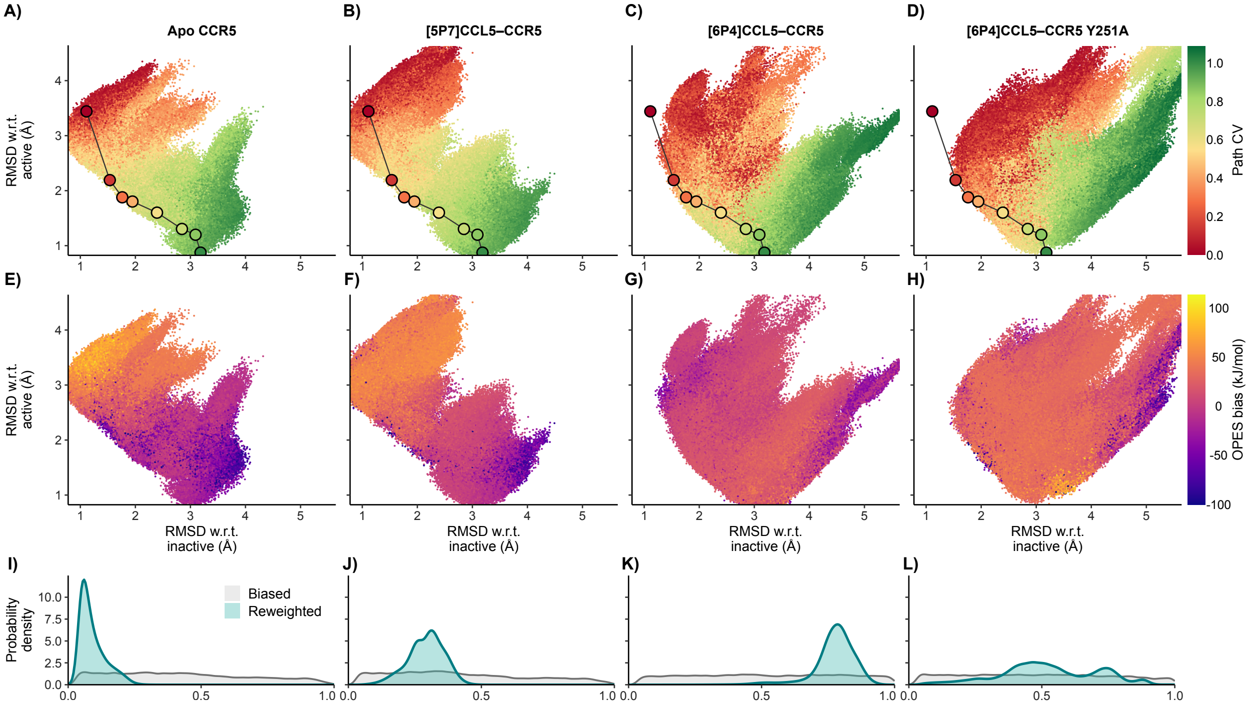


**Figure S4: Sampling and free-energy reconstruction along the Activation Path.** (A–D) Sampled configurations projected according to their RMSDs from the inactive and active CCR5 endpoint structures and coloured according to their AP value. The eight reference structures defining the AP are superimposed. (E–H) The same configurations coloured according to the instantaneous OPES bias. (I–L) Distributions accumulated under the bias and corresponding reweighted distributions along AP. (M–P) Free-energy profiles obtained from the reweighted AP distributions.

#### Microswitch ensembles capture ligand-specific coupling

To elucidate how global shifts in free energy relate to local structural rearrangements, we analysed conserved class A GPCR microswitches (i.e., DRY, NPxxY, PIF) by projecting key residue–residue distances against *AP* (see Fig. S5). Low-energy basins in these figures identify combinations of activation level and local side-chain arrangement that are preferentially sampled, while the overall surface shape indicates whether the evolution of a given distance correlates with the activation path CV or varies independently. For the sake of clarity we selected distances involving significant microswitches to be discussed below. Analogous free-energy surfaces for additional distances, as well as analyses of helical periodicity, are provided in the Supplementary Information (Figs. S4–S5).

**DRY motif.** The DRY motif ($D125^{3\times49}$–$R126^{3\times50}$–$Y127^{3\times51}$), located at the cytoplasmic end of TM3, is a hallmark of class A GPCRs. In many prototypical receptors, stabilization of the inactive state involves the so-called ionic lock between $R^{3\times50}$ and $E^{6\times30}$ [3]. This interaction, however, is not universally conserved. For instance, the position $6 \times 30$ is occupied by an arginine ($R230^{6\times30}$) in CCR5, precluding formation of the canonical ionic lock. In the inactive state of CCR5, $R126^{3\times50}$ is instead stabilised by intra-helical and proximal interactions. In particular, $R126^{3\times50}$ forms a persistent intra-helical salt bridge with $D125^{3\times49}$ and engages $T65^{2\times39}$. Conformations compatible with these contacts are predominantly sampled in the inactive regions of the activation landscape across all three systems (see Fig. S5A and S5B). Upon activation, these inactive-state interactions are progressively disrupted. Along the activation pathway, the $D125^{3\times49}$–$R126^{3\times50}$ distance increases, indicating rupture of the intra-helical salt bridge, and contacts with $T65^{2\times39}$

are lost. Concomitantly, R126$^{3\times50}$ undergoes a positional rearrangement that enables the formation of a new inter-helical polar interaction with Y214$^{5\times58}$ (see Fig. S5C).

**YY motif.** Activation of class A GPCRs involves formation of the conserved *YY*-motif, consisting of Y214$^{5\times58}$ on TM5 and Y297$^{7\times53}$ on TM7. This interaction, which may be direct or mediated by one or more water molecules, stabilises the active-state architecture by promoting coupling between TM5 and TM7 [4]. It is worth stressing that Y297$^{7\times53}$ is also part of the conserved *NPxxY* motif (N293$^{7\times49}$–P294$^{7\times50}$–Y297$^{7\times53}$) located at the cytoplasmic end of TM7 and crucial to propagate perturbation effects due to ligand binding toward the effector binding cavity. As displayed in Fig. S5D, the Y214$^{5\times58}$–Y297$^{7\times53}$ distance systematically decreases along the activation path in all OneOPES simulations. However, the three systems differ markedly in how this interaction is thermodynamically stabilised. In apo–CCR5 and in the [5P7]CCL5-bound receptor, the lowest free-energy regions correspond to conformational states in which the Y214$^{5\times58}$–Y297$^{7\times53}$ interaction is not yet formed. In apo–CCR5, the free-energy minimum is centred at a separation of approximately 12 Å, whereas in the [5P7]CCL5–CCR5 complex the minimum spans a broader range, with distances between 8 and 12 Å. These states are therefore compatible with inactive-like conformations in which the *YY*-motif remains disengaged. By contrast, the [6P4]CCL5–CCR5 complex displays a distinct free-energy minimum at short Y–Y distances, corresponding to a formed YY-motif. Notably, conformations in which the Y214$^{5\times58}$–Y297$^{7\times53}$ distance exceeds 10 Å are not sampled, even within inactive-like regions of *AP* ($AP \leq 0.4$).

In parallel, we also monitored the distance between Y297$^{7\times53}$ and the backbone oxygen of L69$^{2\times43}$ (see Fig. S4), a contact conserved in inactive class A GPCR structures [4]. This distance increases along the activation coordinate, allowing Y297$^{7\times53}$ to form a hydrogen bond with the main-chain oxygen of L69$^{2\times43}$ in the active region of the activation path. In [6P4]CCL5-CCR5, however, the low-energy conformations differ from those of apo-CCR5 and [5P7]CCL5-CCR5: the Y297$^{7\times53}$–L69$^{2\times43}$ contact is not formed in the inactive region, and distances below 4 Å are never explored . This indicates that binding of the superagonist [6P4]CCL5 strongly restricts the conformational space accessible to CCR5 and promotes a re-organisation of the *YY*-motif across the entire free-energy landscape.

**CWxP/PIY motif.** A pivotal component of CCR5's transmembrane core is the conserved hydrophobic cluster formed by the *WxP* motif (W248$^{6\times48}$–P250$^{6\times50}$) and the *PIY* motif (P250$^{6\times50}$-I116$^{3\times40}$-Y244$^{6\times44}$), the CCR5 variant of the canonical *PIF*, which mediate signal transmission between the orthosteric and effector binding sites [4]. Within this hotspot, the W248$^{6\times48}$-I116$^{3\times40}$ distance rules the so-called “*toggle switch*”, with short distances defining the *toggle-in* state and larger separations the *toggle-out* state. In apo–CCR5, this distance shows little correlation with the activation path and populates a broad low-energy range between 5 and 8 Å (see Fig. S5E). Conversely, the toggle switch undergoes a clear activation-dependent transition in the [5P7]CCL5–CCR5 complex, shifting from marked *toggle-out* conformations in inactive-like regions (up to 10 Å at $AP < 0.4$) to *toggle-in* conformations ($\leq 4$ Å) in active-like regions. By contrast, [6P4]CCL5–CCR5 predominantly samples toggle-in conformations (3–7 Å) across the entire activation path, largely independent of activation state.

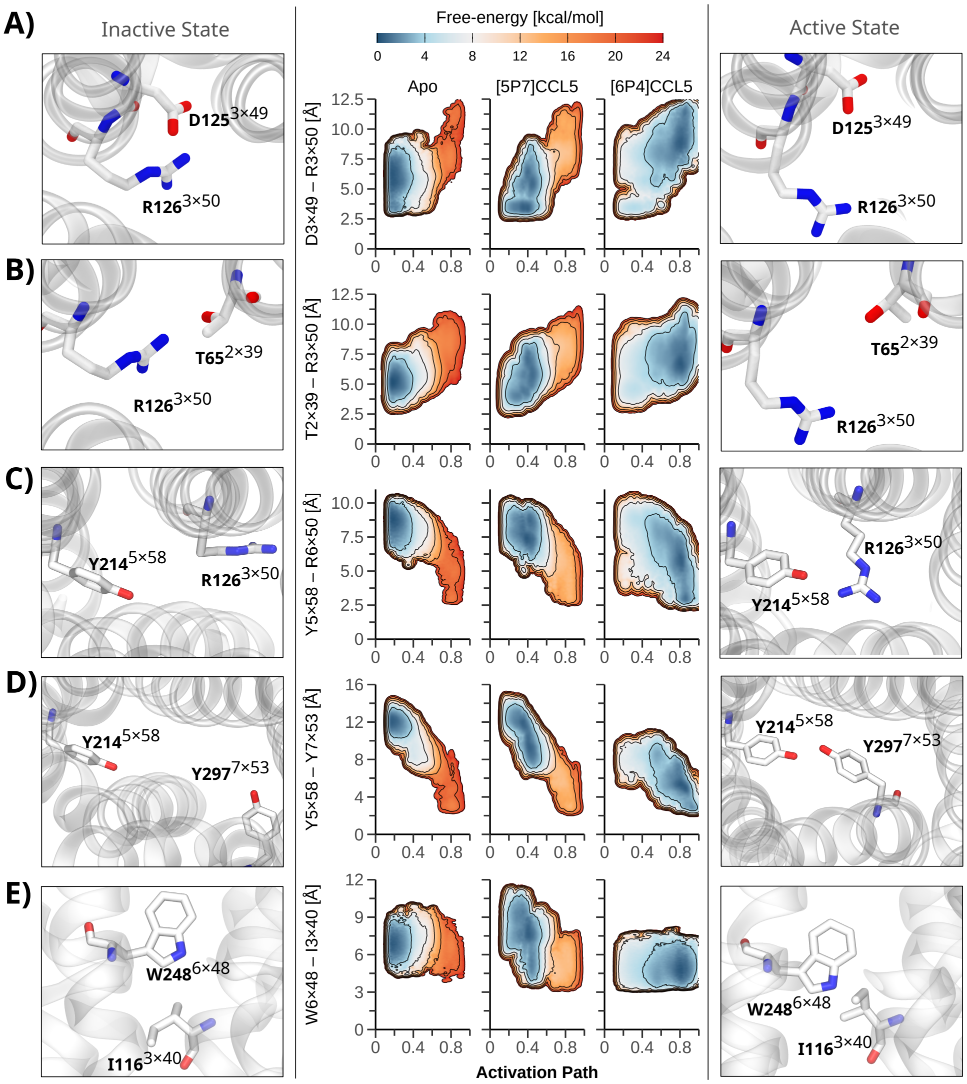



**Figure S5: Behaviour of CCR5's structural motifs during the activation.** **(A-C)** 2D FES reweighting the distances D125$^{3×49}$–R126$^{3×50}$ (**A**), T65$^{2×39}$–R126$^{3×50}$ (**B**), and Y214$^{5×58}$–R126$^{3×50}$ (**C**) as a function of the *Activation Path*. On the left and right sides, insets show network of interactions between T65$^{2×39}$, D125$^{3×49}$, R126$^{3×50}$, and Y214$^{5×58}$ in the inactive and active states, respectively. **(D)** 2D FES reweighting the distance Y214$^{5×58}$–Y297$^{7×53}$ as a function of the *Activation Path*. On the left and right sides, insets show network of interactions between Y214$^{5×58}$ and Y297$^{7×53}$ in the inactive and active states, respectively. **(E)** 2D FES reweighting the distance W248$^{6×48}$–I116$^{3×40}$ as a function of the *Activation Path*. On the left and right sides, insets show network of interactions between W248$^{6×48}$ and I116$^{3×40}$ in the inactive and active states, respectively. All these FES has been obtained for apo-CCR5 (left column), [5P7]CCL5-CCR5 (central column), and [6P4]CCL5-CCR5 (right column), and coloured according to the colorbar on the right side.

### Protein Structure Network and Metapath Representations

Across systems, PSNs exhibited broadly similar connectivity. In the active-like pool, 73% of edges were shared between [5P7]CCL5-CCR5 and [6P4]CCL5-CCR5, with 44 and 49 hubs (degree $>4$), respectively. In the inactive-like pool, 82% of edges were shared, with 46 and 44 hubs. These metrics indicate that the underlying TM-bundle interaction network is largely conserved between ligands in equivalent states.

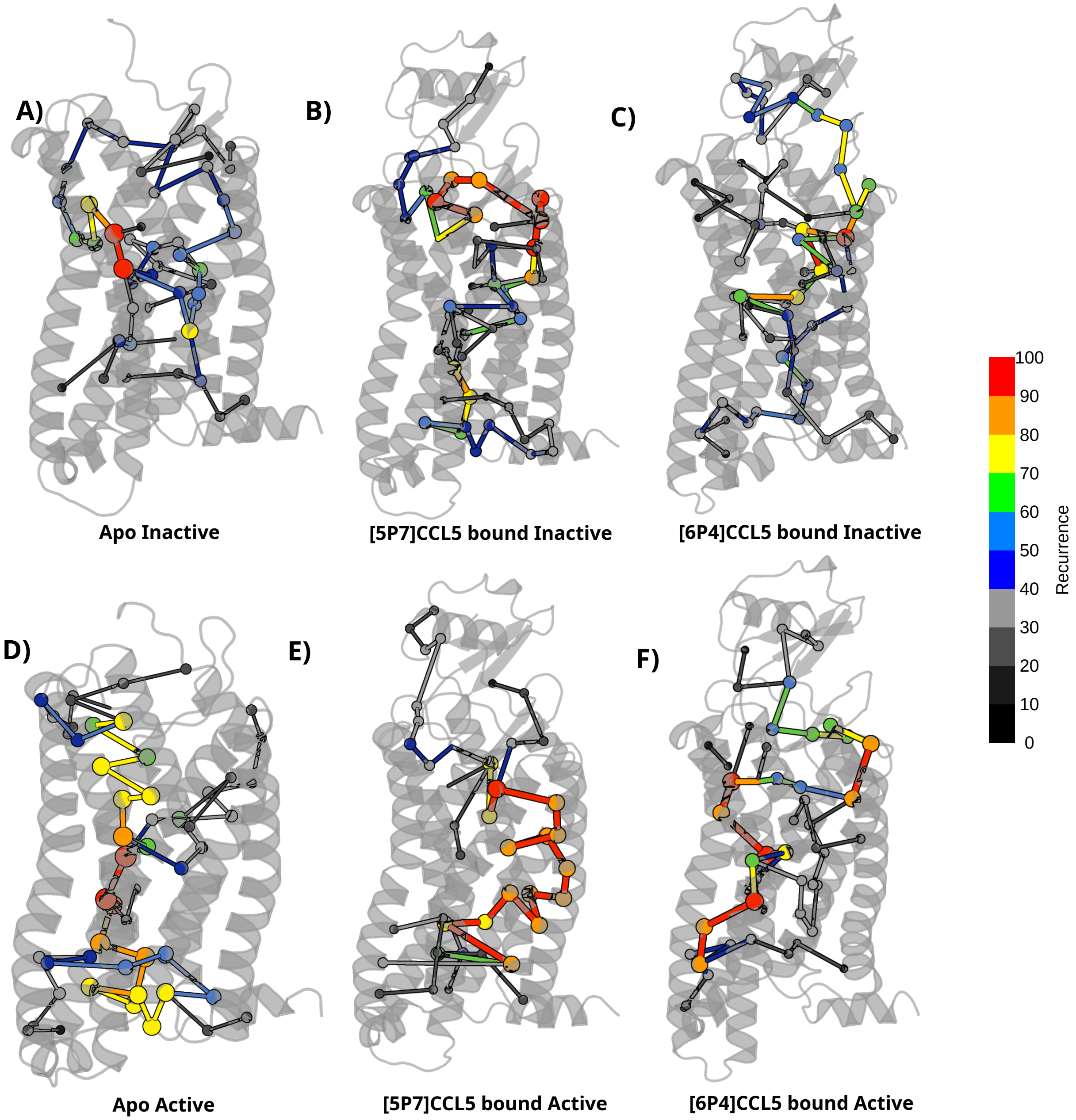


**Figure S6: 3D metapath overview across all CCR5 ensembles.** Metapaths from the PSN analysis are projected onto the receptor structure for inactive-like ensembles (A–C: Apo, [5P7]CCL5-bound, [6P4]CCL5-bound) and active-like ensembles (D–F: Apo, [5P7]CCL5-bound, [6P4]CCL5-bound). Nodes (residues) and edges (links) are colored and scaled by their recurrence, emphasizing the most persistent communication routes and hubs within each conformational state.

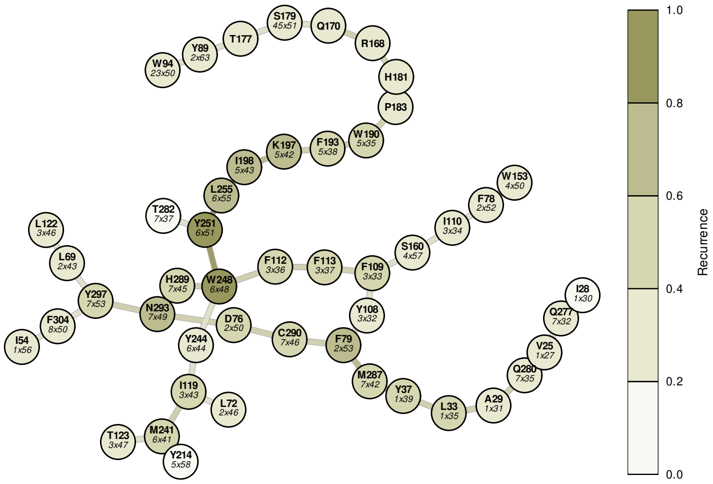


**Figure S7: Metapath representation of Apo CCR5 in the inactive-like conformation.** Each network depicts the most recurrent communication routes identified across the trajectory. Nodes represent residues and edges denote the most frequently visited links along shortest communication paths. Node and edge colors indicate recurrence values, from light (low) to dark (high), reflecting how persistently each connection is maintained within the ensemble.

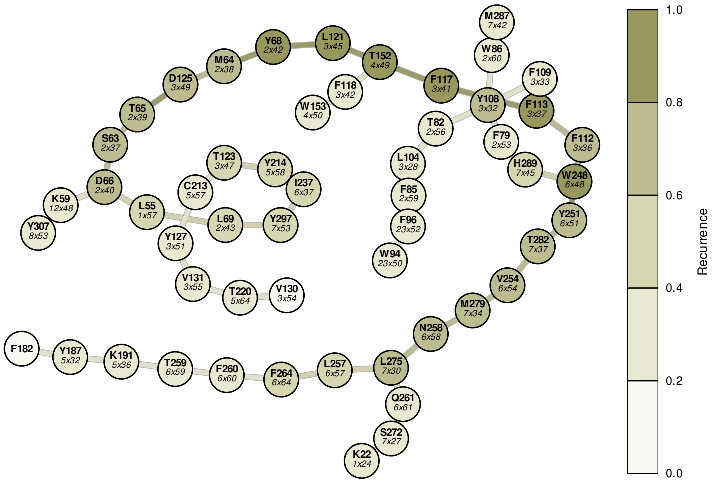


**Figure S8: Metapath representation of Apo CCR5 in the active-like conformation.** Each network depicts the most recurrent communication routes identified across the trajectory. Nodes represent residues and edges denote the most frequently visited links along shortest communication paths. Node and edge colors indicate recurrence values, from light (low) to dark (high), reflecting how persistently each connection is maintained within the ensemble.

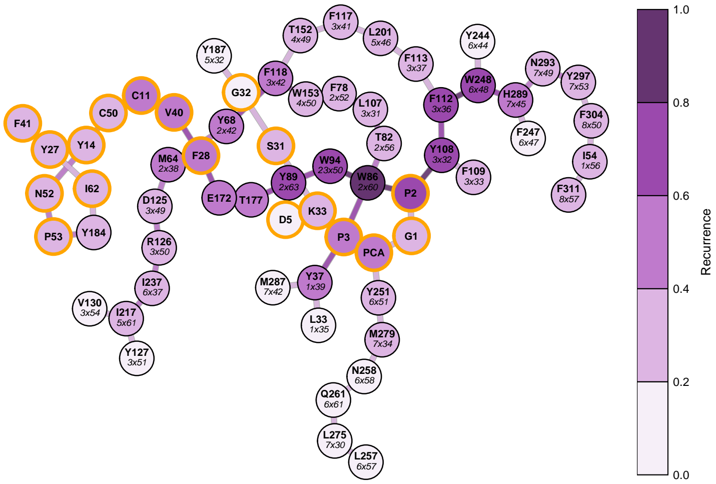


**Figure S9: Metapath representation of [6P4]CCL5–CCR5 in the inactive-like conformation.** Each network depicts the most recurrent communication routes identified across the trajectory. Nodes represent residues and edges denote the most frequently visited links along shortest communication paths. Node and edge colors indicate recurrence values, from light (low) to dark (high), reflecting how persistently each connection is maintained within the ensemble.

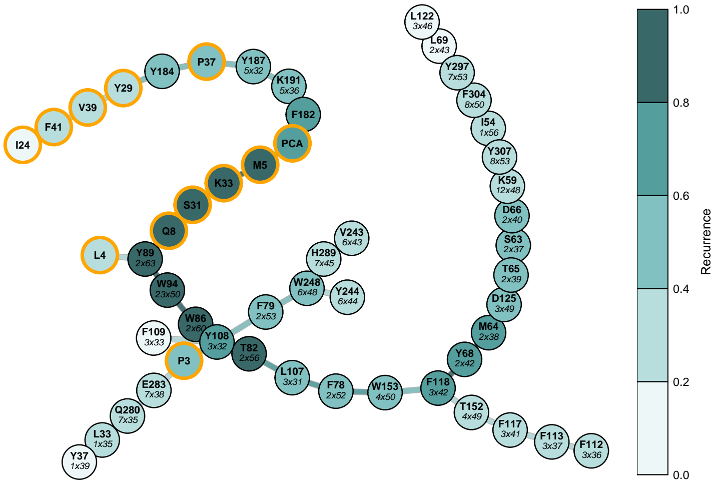


**Figure S10: Metapath representation of [5P7]CCL5–CCR5 in the inactive-like conformation.** Each network depicts the most recurrent communication routes identified across the trajectory. Nodes represent residues and edges denote the most frequently visited links along shortest communication paths. Node and edge colors indicate recurrence values, from light (low) to dark (high), reflecting how persistently each connection is maintained within the ensemble.

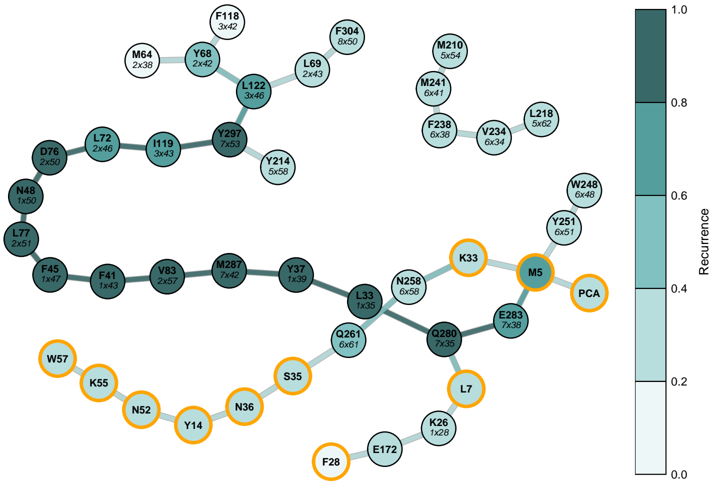


**Figure S11: Metapath representation of [5P7]CCL5–CCR5 in the active-like conformation.** Each network depicts the most recurrent communication routes identified across the trajectory. Nodes represent residues and edges denote the most frequently visited links along shortest communication paths. Node and edge colors indicate recurrence values, from light (low) to dark (high), reflecting how persistently each connection is maintained within the ensemble.

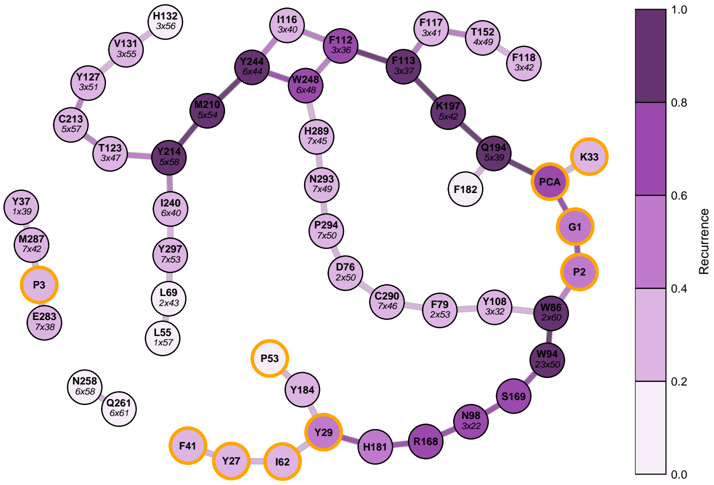


**Figure S12: Metapath representation of [6P4]CCL5–CCR5 in the active-like conformation.** Each network depicts the most recurrent communication routes identified across the trajectory. Nodes represent residues and edges denote the most frequently visited links along shortest communication paths. Node and edge colors indicate recurrence values, from light (low) to dark (high), reflecting how persistently each connection is maintained within the ensemble.

#### Metapath Comparisons Between Ligands

being the amount of shared residues with higher overlap in inactive pool of conformaitons wrt active. and also the role of w248 as a relay in w248 that is visibly more connected in 6p4 as discussed in the main.

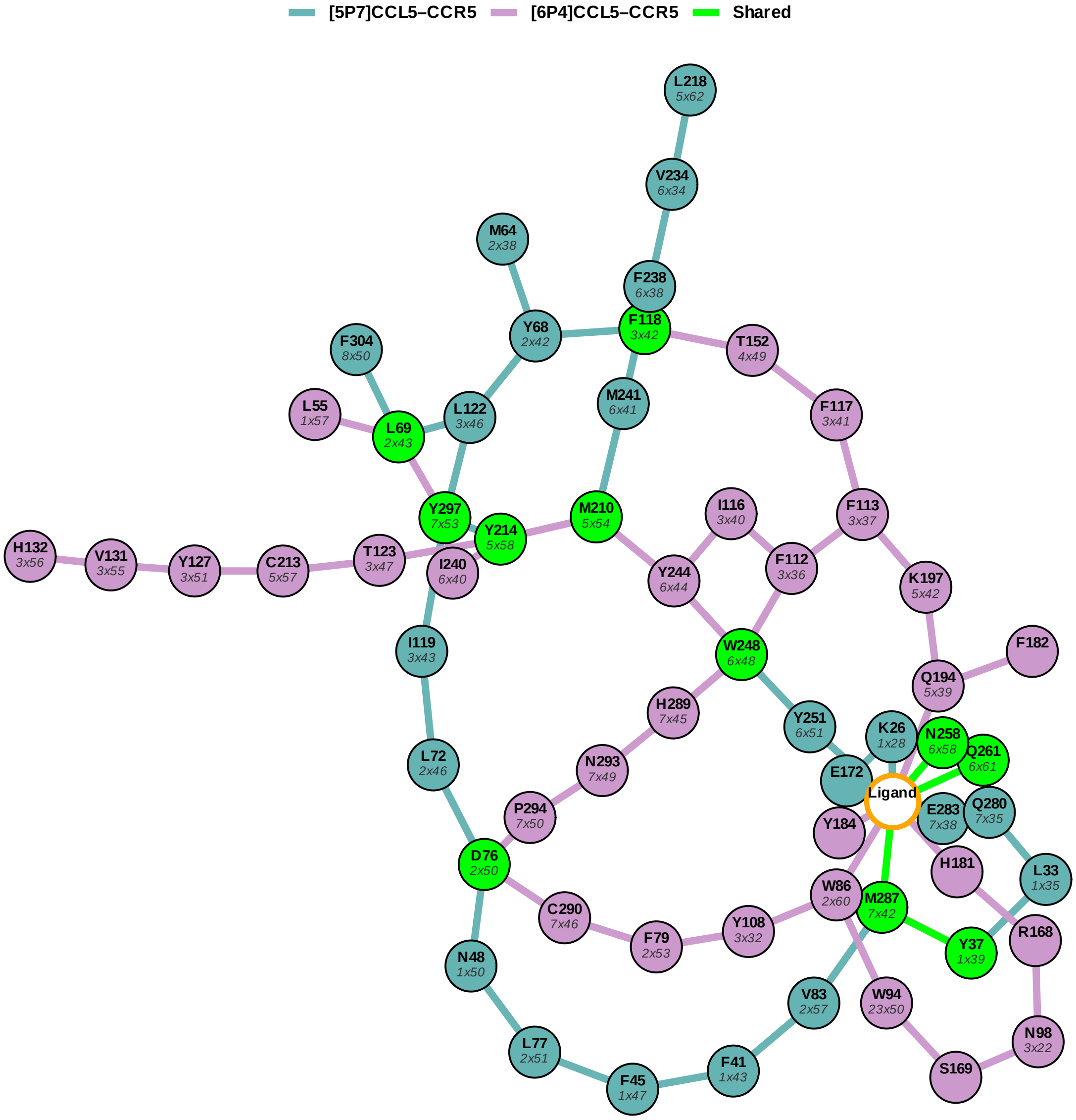



**Figure S13: Comparison of global metapaths for [5P7]CCL5–CCR5 and [6P4]CCL5–CCR5 in the active-like conformation.** Each network depicts the most recurrent communication routes identified along shortest paths connecting dynamically correlated residues. Nodes represent amino acids and edges denote frequently visited links within these routes. Elements specific to [5P7]CCL5–CCR5 are shown in teal, those specific to [6P4]CCL5–CCR5 in purple, and those shared by both systems in green. The ligand meta-node is displayed as a white circle with an orange border.

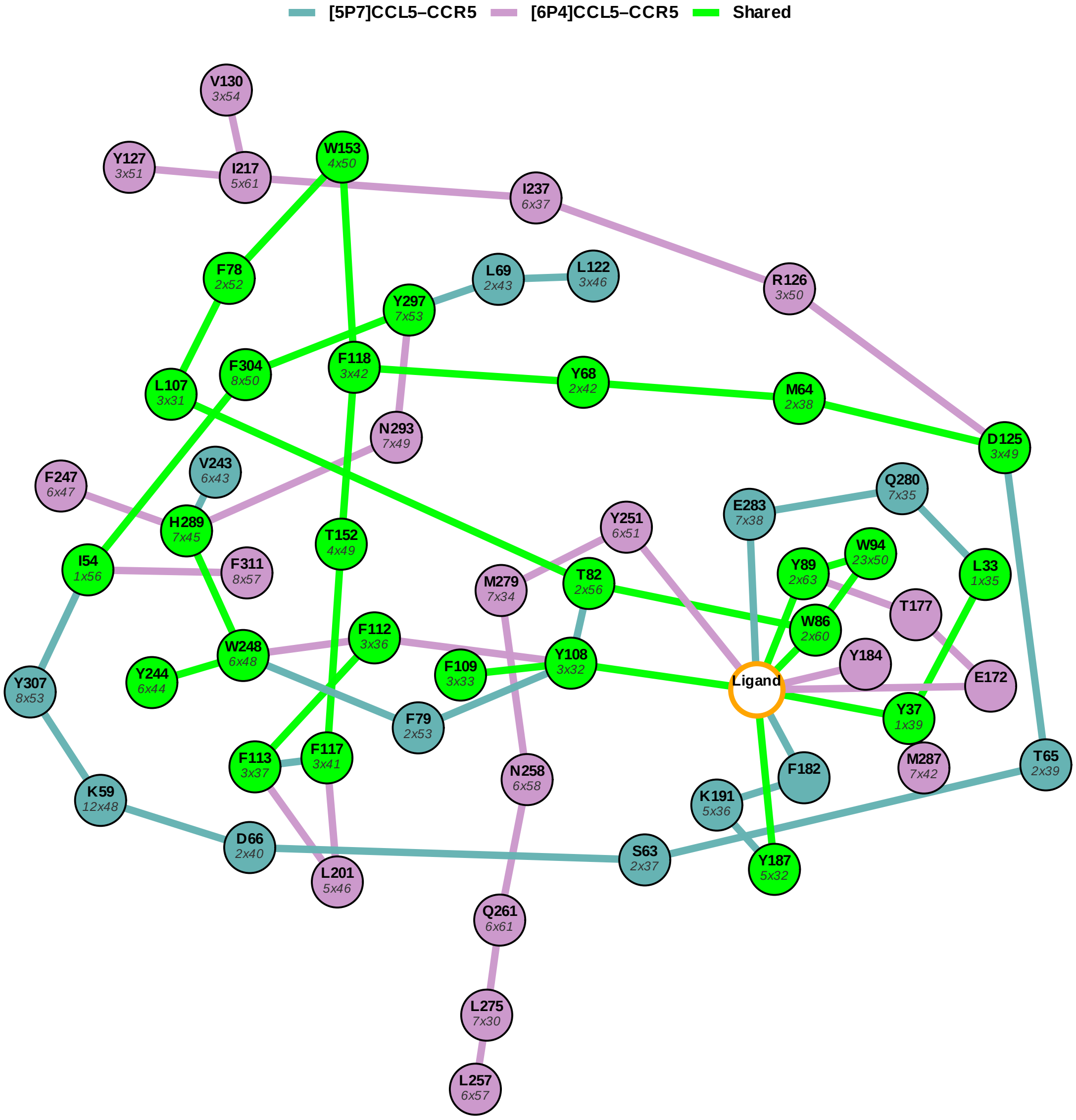


**Figure S14: Comparison of global metapaths for [5P7]CCL5–CCR5 and [6P4]CCL5–CCR5 in the inactive-like conformation.** Each network depicts the most recurrent communication routes identified along shortest paths connecting dynamically correlated residues. Nodes represent amino acids and edges denote frequently visited links within these routes. Elements specific to [5P7]CCL5–CCR5 are shown in teal, those specific to [6P4]CCL5–CCR5 in purple, and those shared by both systems in green. The ligand meta-node is displayed as a white circle with an orange border.

### S3 Supplementary Results: Y251A pharmacology (Fig. 5)

Binding, calcium, and arrestin-2 (Arr2) BRET assays were each performed in three independent experiments (n = 3), each on separately seeded assay plates. Technical replicates are the wells within one experiment (binding: three per condition; calcium and BRET: four per condition) or the replicate samples within one flow cytometry measurement. Assay methods are described in Methods 4.6–4.10.

#### Individual saturation binding experiments

Saturation binding of TAMRA-labeled [5P7]CCL5 and [6P4]CCL5 was measured in three independent experiments per ligand (Fig. S15, Table S3). Each concentration was measured in technical triplicate on HEK-CCR5, HEK-CCR5.Y251A, and parental HEK293T cells, and specific binding was calculated by subtracting the no-ligand signal and the signal on parental cells at the same concentration (Methods 4.7). Each experiment and cell line was fitted separately with a three-parameter model (Hill slope = 1, Bottom = 0, Top free). The fitted Top of each experiment and cell line was used to normalize the data shown in Fig. 5A,B. Four-parameter fits were not used because they were unstable for [6P4]CCL5 on Y251A CCR5, for which the maximum was not reached at the highest concentration (115 nM). The fitted EC50 is the half-maximal binding concentration and is reported as an apparent binding affinity, not as a formal Kd.

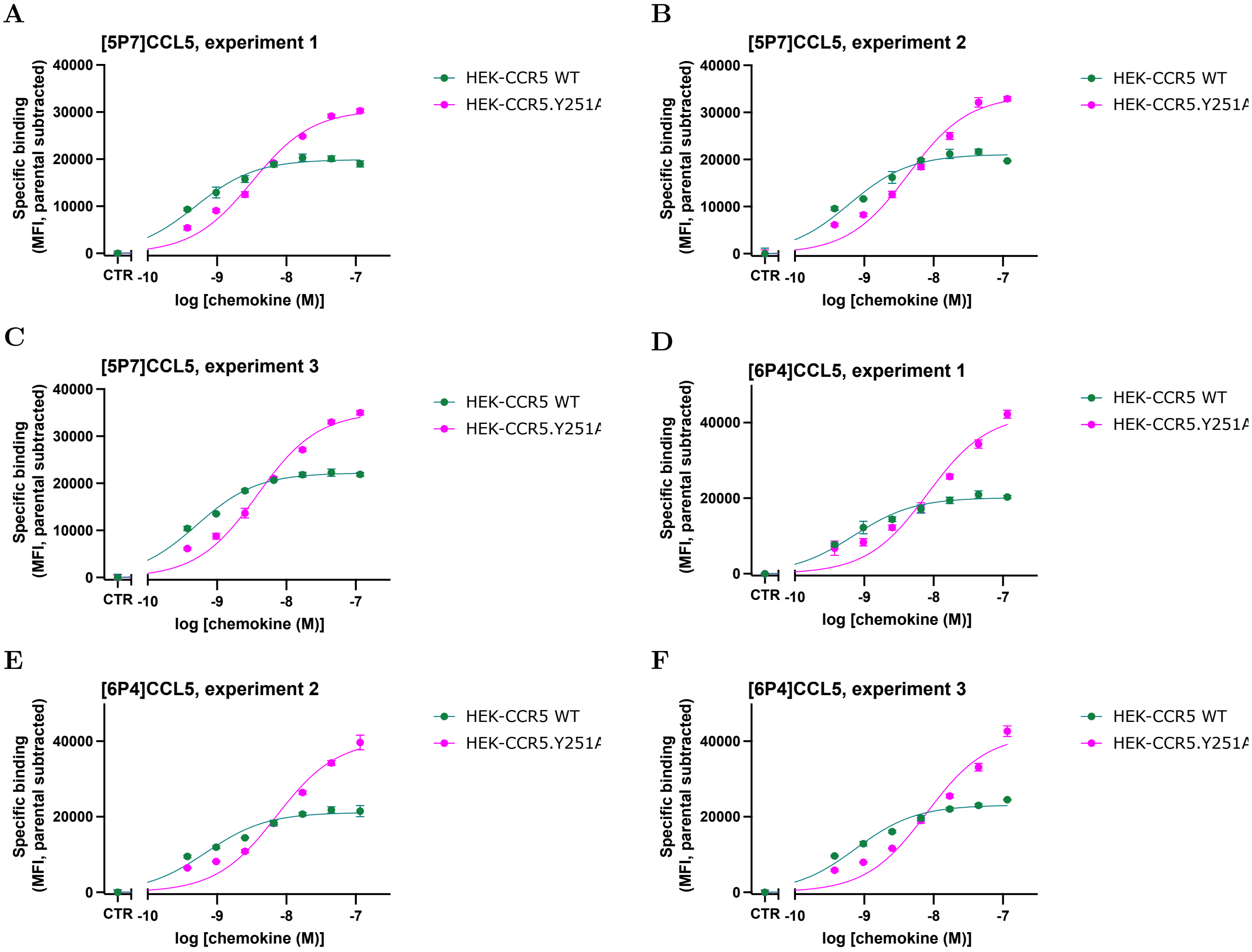


**Figure S15: Individual saturation binding experiments.** Specific binding (MFI, parental cells subtracted) of TAMRA-labeled [5P7]CCL5 (A–C) and [6P4]CCL5 (D–F) to HEK-CCR5 (teal) and HEK-CCR5.Y251A (magenta) cells in independent experiments 1–3. Each symbol is the mean of n = 3 technical replicate wells per cell line at that concentration, and error bars show the standard deviation (SD) of these wells. The no-chemokine control (CTR) was also measured in n = 3 wells per cell line, and parental HEK293T cells were measured in n = 3 wells per concentration for background subtraction. The fits were performed on the individual wells. Lines are fits (three parameters, Hill slope = 1, Bottom = 0, Top free). CTR, no chemokine.

#### Individual calcium experiments

Calcium responses to [5P7]CCL5 and [6P4]CCL5 were measured in three independent experiments with four technical wells per condition (Fig. S16, Table S3). The response is the peak height of the Fluo-8 signal (F/F0 − 1) after ligand addition, calculated as described in Methods 4.8. The raw per-well data of each experiment were fitted for [6P4]CCL5 with a three-parameter model (Hill slope = 1) with Bottom free, because the baseline is not zero. The span (Top − Bottom) of the WT [6P4]CCL5 fit of each experiment was used to normalize the data shown in Fig. 5C. [5P7]CCL5 elicited no detectable calcium response on either receptor, and no EC50 was determined. The Y251A curve does not plateau at the highest concentration, so its fitted top and EC50 are less certain.

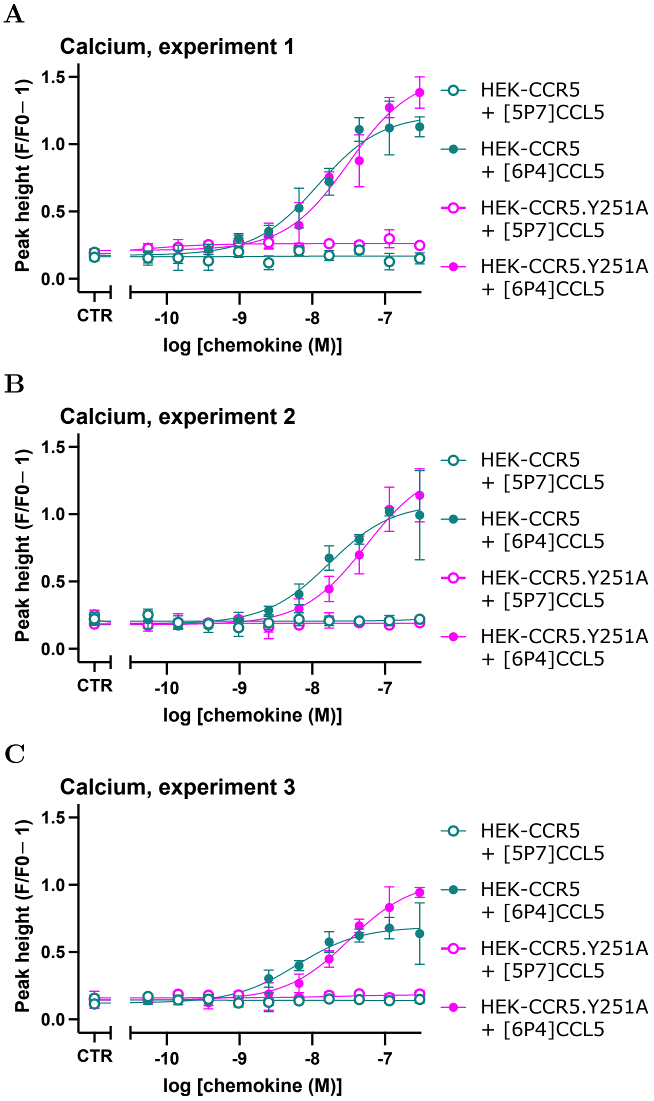


**Figure S16: Individual calcium experiments.** Peak height ($F/F0 - 1$) of the Fluo-8 signal after addition of [5P7]CCL5 (open symbols) or [6P4]CCL5 (filled symbols) to HEK-CCR5 (teal) and HEK-CCR5.Y251A (magenta) cells in independent experiments 1–3 (A–C). Each symbol is the mean of $n = 4$ technical replicate wells per cell line and ligand at that concentration, and error bars show the standard deviation (SD) of these wells. The no-chemokine (vehicle) control (CTR) comprised $n = 8$ wells per cell line, the same wells serving for both ligands, and is plotted as two symbols of $n = 4$ wells each. The fits were performed on the individual wells. Lines are fits for [6P4]CCL5 (three parameters, Hill slope = 1, Bottom free). No EC50 was determined for [5P7]CCL5. The Y251A curve does not plateau at the highest concentration, so its fitted top and EC50 are less certain. CTR, no chemokine.

#### Individual Arr2 BRET experiments

Arr2 recruitment was measured by BRET in three independent experiments with four technical wells per condition (Fig. S17, Table S3) and quantified as the area under the $\Delta$BRET curve over the 10 min after ligand addition (Methods 4.9). The pre-ligand BRET ratio and the buffer-only curve were subtracted before integration, so the resulting AUC values were already trace-level blank-subtracted; the corresponding vehicle-well AUC was then subtracted before normalization. The raw per-well AUC values of each experiment were fitted for [6P4]CCL5 with a three-parameter model (Hill slope = 1) with Bottom free, and the span of the

WT [6P4]CCL5 fit of each experiment was used to normalize the data shown in Fig. 5D. [5P7]CCL5 did not elicit detectable recruitment on either receptor, and no EC50 was determined.

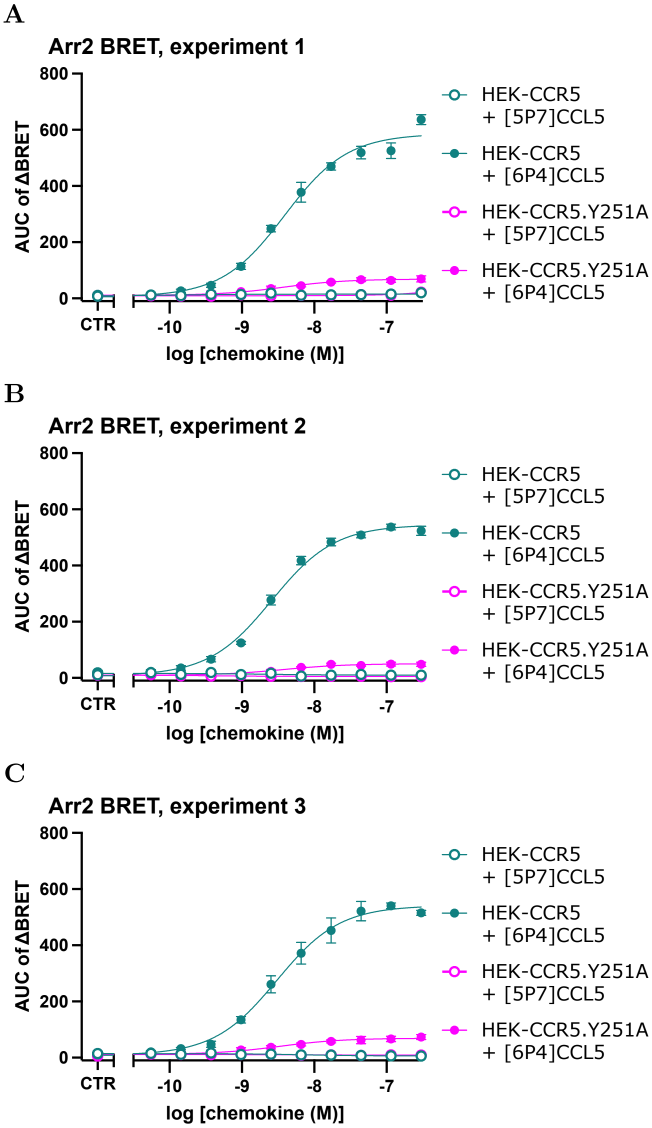


**Figure S17: Individual Arr2 BRET experiments.** Arr2 recruitment (area under the ΔBRET curve, blank-subtracted) after addition of [5P7]CCL5 (open symbols) or [6P4]CCL5 (filled symbols) to HEK-CCR5-Rluc8 (teal) and HEK-CCR5.Y251A-Rluc8 (magenta) reporter cells in independent experiments 1–3 (A–C). Each symbol is the mean of $n = 4$ technical replicate wells per cell line and ligand at that concentration, and error bars show the standard deviation (SD) of these wells. The no-chemokine (vehicle) control (CTR) comprised $n = 8$ wells per cell line, the same wells serving for both ligands, and is plotted as two symbols of $n = 4$ wells each. The fits were performed on the individual wells. Lines are fits for [6P4]CCL5 (three parameters, Hill slope = 1, Bottom free). No EC50 was determined for [5P7]CCL5. CTR, no chemokine.

#### Surface expression and correction of maximal responses for receptor expression

Surface CCR5 was measured by flow cytometry on the cells used in each assay (Methods 4.6). Table S2A lists the background-subtracted anti-CCR5 (APC) median fluorescence intensity (MFI) of HEK-CCR5 and HEK-CCR5.Y251A cells and the Y251A/WT ratio for each experiment. The Y251A/WT ratio was 2.0–2.4

on the cells of the binding assays, 1.73–2.05 (mean 1.9) on the calcium assay cells, and 0.39–0.66 (mean 0.56) on the BRET reporter cells. YFP-Arr2 fluorescence of the reporter cells is listed for reference.

**BRET maximal response.** For each experiment, the Emax ratio (Y251A/WT) was divided by the Y251A/WT surface-CCR5 ratio measured on the cells of that experiment (background-subtracted APC MFI), and the per-experiment values were averaged. The Emax ratio (Y251A/WT, fitted span of the [6P4]CCL5 curve) was 0.099, 0.077, and 0.11 in experiments 1–3 (mean 0.094, a reduction of about 90%). After division by the surface-receptor ratios (0.63, 0.66, 0.39), the per-receptor values were 0.16, 0.12, and 0.27 (mean 0.18, a reduction of about 80%). The same calculation for the binding and calcium assays is given in Table S2B. Binding maxima are the fitted Top, and calcium and BRET maxima are the fitted span (Top − Bottom) of the per-experiment fits in Table S3B.

**Table S2: Surface CCR5 expression and correction of Y251A maximal responses for receptor expression.** (A) Surface CCR5 on the cells of each assay (anti-CCR5, APC channel; YFP-Arr2 reporter, YFP channel), after subtraction of the parental-cell background. Each value is the mean of technical replicate samples (three per cell line for the binding and calcium cells, two for the BRET cells), and each row is one independent experiment. (B) Maximal response of Y251A relative to WT, the Y251A/WT surface-receptor ratio measured on the cells of the same experiment, and the maximal-response ratio divided by the expression ratio (per receptor), with mean ± SD of the three experiments.

**(A)**

| Cells | Exp. | HEK-CCR5 (MFI) | HEK-CCR5.Y251A (MFI) | Y251A/WT |
| --- | --- | --- | --- | --- |
| Binding cells, [5P7]CCL5 experiments | 1 | 496,375 | 1,196,515 | 2.41 |
| | 2 | 474,020 | 1,047,038 | 2.21 |
| | 3 | 655,569 | 1,337,446 | 2.04 |
| Binding cells, [6P4]CCL5 experiments | 1 | 334,828 | 783,494 | 2.34 |
| | 2 | 426,143 | 882,830 | 2.07 |
| | 3 | 464,305 | 926,598 | 2.00 |
| Calcium assay cells | 1 | 365,921 | 657,462 | 1.80 |
| | 2 | 293,189 | 599,852 | 2.05 |
| | 3 | 453,879 | 785,187 | 1.73 |
| BRET reporter cells, anti-CCR5 | 1 | 1,003,353 | 635,968 | 0.63 |
| | 2 | 423,607 | 278,535 | 0.66 |
| | 3 | 753,411 | 296,292 | 0.39 |
| BRET reporter cells, YFP-Arr2 | 1 | 1,970,576 | 1,240,187 | 0.63 |
| | 2 | 1,262,636 | 735,586 | 0.58 |
| | 3 | 1,351,117 | 781,822 | 0.58 |

**(B)**

| Assay | Exp. | Maximal response, Y251A/WT | Surface receptor, Y251A/WT | Per receptor (ratio / expression ratio) |
| --- | --- | --- | --- | --- |
| Binding [5P7]CCL5 | 1 | 1.53 | 2.41 | 0.63 |
| | 2 | 1.59 | 2.21 | 0.72 |
| | 3 | 1.58 | 2.04 | 0.78 |
| | **Mean ± SD** | **1.57 ± 0.033** | **2.22 ± 0.19** | **0.71 ± 0.071** |
| Binding [6P4]CCL5 | 1 | 2.10 | 2.34 | 0.90 |
| | 2 | 1.91 | 2.07 | 0.92 |
| | 3 | 1.81 | 2.00 | 0.91 |
| | **Mean ± SD** | **1.94 ± 0.15** | **2.14 ± 0.18** | **0.91 ± 0.012** |
| Calcium [6P4]CCL5 | 1 | 1.25 | 1.80 | 0.69 |
| | 2 | 1.32 | 2.05 | 0.64 |
| | 3 | 1.57 | 1.73 | 0.91 |
| | **Mean ± SD** | **1.38 ± 0.17** | **1.86 ± 0.17** | **0.75 ± 0.14** |
| BRET Arr2 [6P4]CCL5 | 1 | 0.099 | 0.63 | 0.16 |
| | 2 | 0.077 | 0.66 | 0.12 |

| Assay | Exp. | Maximal response, Y251A/WT | Surface receptor, Y251A/WT | Per receptor (ratio / expression ratio) |
| --- | --- | --- | --- | --- |
| | 3 | 0.11 | 0.39 | 0.27 |
| | **Mean ± SD** | **0.094 ± 0.016** | **0.56 ± 0.15** | **0.18 ± 0.081** |

#### Experiment provenance and individual-experiment values

Table S3A lists the experimental runs used for Fig. 5, and Table S3B lists the per-experiment fit values. The EC50 values and 95% confidence intervals in the main text are from fits in which the three independent experiments were treated as replicates; Table S3B lists the fits of each experiment separately.

**Table S3: Experiment provenance and individual-experiment values.** (A) Independent experiments (Exp.) used for Fig. 5, with the laboratory run label and the date contained in the name of the raw-data folder. Technical replicates are wells within an experiment. Calcium and BRET experiments contain both ligands and both cell lines. (B) EC50 (for binding, the half-maximal binding concentration, i.e., the apparent binding affinity) and maximal response of each independent experiment, from separate fits of each experiment (three-parameter model, Hill slope = 1; binding, Bottom = 0 and Top free; calcium and BRET, Bottom free), with mean ± SD of the three experiments. Maximal response is the fitted Top (binding, MFI) or the span Top − Bottom (calcium, F/F0 − 1; BRET, AUC of ΔBRET). No EC50 was determined for [5P7]CCL5 in the calcium and BRET assays (no detectable response).

**(A)**

| Assay | Exp. | Run label | Date in raw-data folder name | Technical replicates |
| --- | --- | --- | --- | --- |
| Binding, [5P7]CCL5 | 1 | rep1 | 2026-04-30 | 3 wells |
| | 2 | rep5 | 2026-05-19 | |
| | 3 | rep6 | 2026-05-20 | |
| Binding, [6P4]CCL5 | 1 | rep2 | 2026-05-05 | 3 wells |
| | 2 | rep5 | 2026-05-19 | |
| | 3 | rep6 | 2026-05-20 | |
| Calcium | 1 | replicate 2 | 2026-04-24 | 4 wells |
| | 2 | replicate 4 | 2026-04-30 | |
| | 3 | replicate 5 | 2026-05-08 | |
| Arr2 BRET | 1 | replicate 1 | 2026-03-19 | 4 wells |
| | 2 | replicate 2 | 2026-03-20 | |
| | 3 | replicate 3 | 2026-03-20 | |

**(B)**

| | Exp. 1 | Exp. 2 | Exp. 3 | Mean ± SD |
| --- | --- | --- | --- | --- |
| **EC50 (nM)** | | | | |
| Binding [5P7]CCL5, HEK-CCR5 | 0.49 | 0.61 | 0.51 | 0.53 ± 0.07 |
| Binding [5P7]CCL5, HEK-CCR5.Y251A | 3.2 | 4.3 | 3.8 | 3.8 ± 0.54 |
| Binding [6P4]CCL5, HEK-CCR5 | 0.70 | 0.70 | 0.75 | 0.72 ± 0.03 |
| Binding [6P4]CCL5, HEK-CCR5.Y251A | 8.2 | 7.2 | 7.9 | 7.7 ± 0.50 |
| Calcium [6P4]CCL5, HEK-CCR5 | 12.0 | 17.0 | 6.2 | 11.7 ± 5.4 |
| Calcium [6P4]CCL5, HEK-CCR5.Y251A | 31.7 | 54.9 | 32.0 | 39.5 ± 13.3 |
| Arr2 BRET [6P4]CCL5, HEK-CCR5 | 3.9 | 2.6 | 3.0 | 3.2 ± 0.67 |
| Arr2 BRET [6P4]CCL5, HEK-CCR5.Y251A | 3.7 | 3.7 | 3.4 | 3.6 ± 0.21 |
| **Fold change in EC50 (Y251A/WT) in each experiment** | | | | |
| Binding [5P7]CCL5 | 6.6 | 7.0 | 7.6 | |
| Binding [6P4]CCL5 | 11.6 | 10.3 | 10.5 | |
| Calcium [6P4]CCL5 | 2.6 | 3.2 | 5.2 | |
| **Maximal response, as fitted** | | | | |
| Binding [5P7]CCL5, HEK-CCR5 (MFI) | 19,932 | 21,096 | 22,205 | 21,077 ± 1,137 |
| Binding [5P7]CCL5, HEK-CCR5.Y251A (MFI) | 30,485 | 33,580 | 35,120 | 33,062 ± 2,360 |
| Binding [6P4]CCL5, HEK-CCR5 (MFI) | 20,151 | 21,135 | 23,101 | 21,462 ± 1,502 |
| Binding [6P4]CCL5, HEK-CCR5.Y251A (MFI) | 42,289 | 40,355 | 41,823 | 41,489 ± 1,010 |

| | **Exp. 1** | **Exp. 2** | **Exp. 3** | **Mean ± SD** |
| --- | --- | --- | --- | --- |
| Calcium [6P4]CCL5, HEK-CCR5 (F/F0 − 1) | 1.04 | 0.90 | 0.57 | 0.84 ± 0.24 |
| Calcium [6P4]CCL5, HEK-CCR5.Y251A (F/F0 − 1) | 1.30 | 1.18 | 0.89 | 1.12 ± 0.21 |
| Arr2 BRET [6P4]CCL5, HEK-CCR5 (AUC) | 580.7 | 538.0 | 533.2 | 550.7 ± 26.2 |
| Arr2 BRET [6P4]CCL5, HEK-CCR5.Y251A (AUC) | 57.7 | 41.2 | 57.1 | 52.0 ± 9.4 |

#### Analysis notes

**Independent experiments and technical replicates.** Independent experiments were performed on separately seeded assay plates. Technical replicates are wells within an experiment. For Fig. 5 and for the pooled fits reported in the main text, each independent experiment contributes one point per concentration (the mean of its technical replicates), and the three independent experiments were treated as replicates.

**Normalization.** Binding data were normalized to the fitted Top of the same experiment and cell line. Calcium and BRET data were normalized to the span of the WT [6P4]CCL5 fit of the same experiment (WT and Y251A both divided by the WT span, so that differences in maximal response are preserved), after subtraction of the vehicle response.

**Fit models.** Concentration–response curves were fitted with the three-parameter model (log[agonist] versus response, Hill slope = 1). Bottom was constrained to 0 for binding and for normalized aggregate data, and was free for raw calcium and BRET data.

### References


[1] Davide Branduardi, Francesco Luigi Gervasio, and Michele Parrinello. From A to B in free energy space. *The Journal of Chemical Physics*, 126(5):054103, February 2007.

[2] Ladislav Hovan, Federico Comitani, and Francesco L. Gervasio. Defining an Optimal Metric for the Path Collective Variables. *Journal of Chemical Theory and Computation*, 15(1):25–32, January 2019.

[3] A. J. Venkatakrishnan, Xavier Deupi, Guillaume Lebon, Christopher G. Tate, Gebhard F. Schertler, and M. Madan Babu. Molecular signatures of G-protein-coupled receptors. *Nature*, 494(7436):185–194, February 2013.

[4] Alexander S. Hauser, Albert J. Kooistra, Christian Munk, Franziska M. Heydenreich, Dmitry B. Veprintsev, Michel Bouvier, M. Madan Babu, and David E. Gloriam. GPCR activation mechanisms across classes and macro/microscales. *Nature Structural & Molecular Biology*, 28(11):879–888, November 2021.
